# Transcriptomic features of limbic/striatal circuits associate with learning in hyperactive *Myt1l* haploinsufficient mice

**DOI:** 10.64898/2026.12.22.776228

**Authors:** Emma F. Jones, Chantelle L. Murrell, Katherine B. McCullough, Monsurat Nasiru, Andrew Nwacha, Kelli McFarland White, Mati Nemera, Anjee Feng, Kim Boua, Rinaldo D’Souza, Jungeun Ji, Travis Law, Rebecca Mellor, Weiqing Ji, Sneha Chaturvedi, Catrina Fronick, Jennifer Ponce, Rebecca Chase, Matt Gaidica, Hysell V. Oviedo, Robert Fulton, Robi D. Mitra, Harrison W. Gabel, Alexxai V. Kravitz, Susan E. Maloney, Joseph D. Dougherty

**Affiliations:** Washington University in St. Louis School of Medicine, Department of Genetics; Washington University in St. Louis School of Medicine, Department of Psychiatry; Washington University in St. Louis School of Medicine, Department of Neuroscience; Washington University in St. Louis School of Medicine, Department of Anesthesiology; McDonnell Genome Institute, Washington University in St. Louis; Intellectual and Developmental Disabilities Research Center, Washington University in St. Louis; McKelvey School for Biomedical Engineering, Washington University in St. Louis. St. Louis, MO, 63110, United States

**Keywords:** MYT1L Syndrome, Behavior, Neurodevelopmental Disorder, Gene Expression, Rare Disease, Transcriptomics

## Abstract

Graphical Abstract

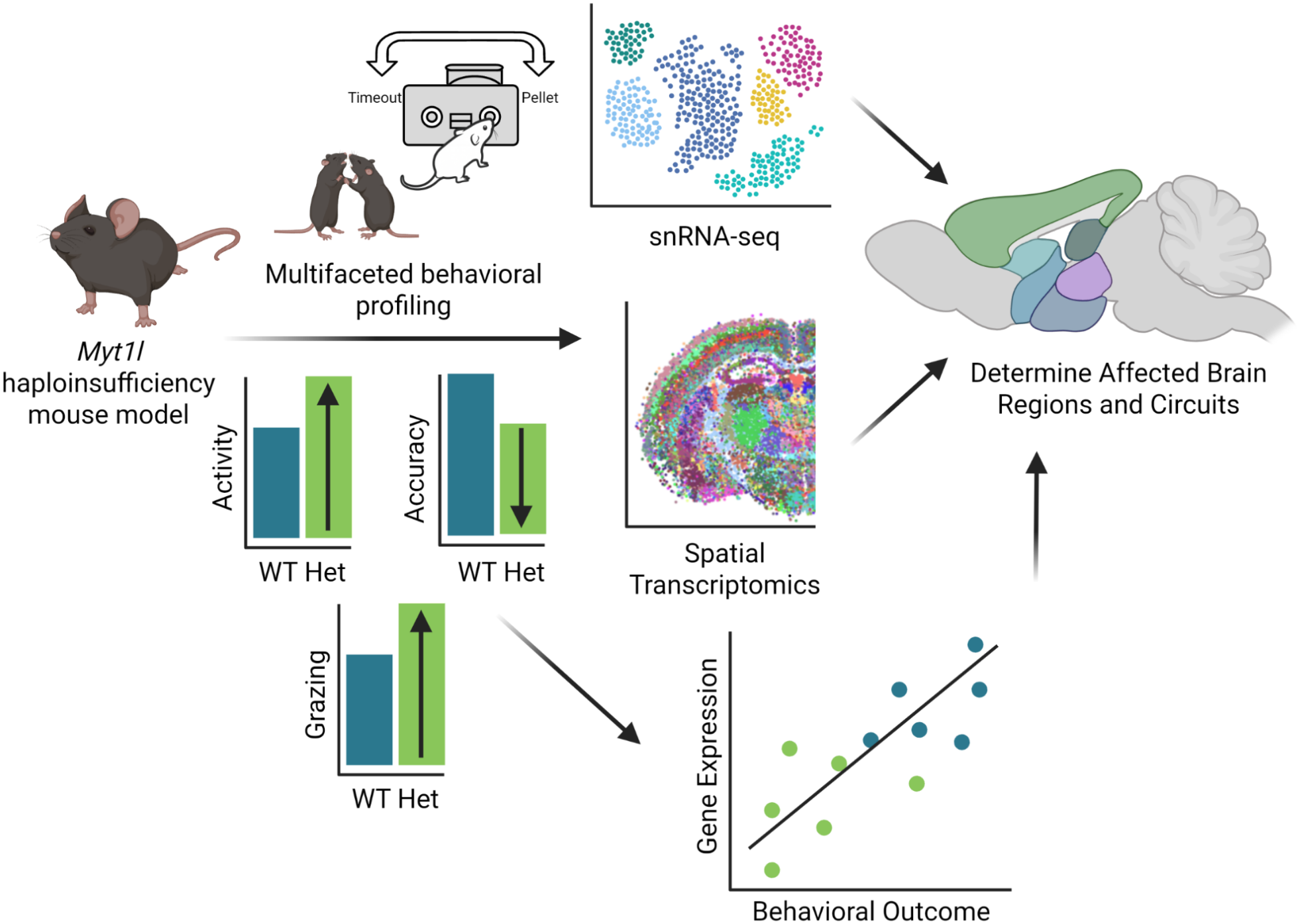

*MYT1L* haploinsufficiency causes MYT1L Syndrome, characterized by broad neurodevelopmental delays and significant challenges for patients/families due to emotional dysregulation, inattention, hyperactivity, and impulsivity. Here, using a comprehensive activity and learning pipeline on MYT1L Syndrome model mice and littermate controls, we demonstrate that individual mice exhibit stable, trait-like behavioral patterns across multiple tasks, revealing an interconnected axis of activity, learning, and behavioral regulation. Further, *Myt1l* haploinsufficiency profoundly impacts this trait, driving substantial home-cage hyperactivity and deficits in accuracy on learning tasks – tasks thought to be associated with limbic function. To understand the links between behavior and brain development, we collected >2 million single-cell and spatial transcriptomic profiles across >30 mice comparing limbic and non-limbic regions, and related molecular features to individualistic behavior in a substantial subset of these mice. We found that the hippocampus, not cortex, carries the largest transcriptional burden in this model. Further, integrated analysis of transcriptomics and behavioral outcomes revealed strong disruptions of gene expression across specific limbic and striatal cells in both wild-type and *Myt1l* haploinsufficient mice, and enabled association of specific genes and cell types with learning and feeding behaviors across typical and atypical development of the brain.

## INTRODUCTION

Studying genes associated with neurodevelopmental and psychiatric disorders (NPDs) enables elucidation of how molecular changes, such as gene expression alterations, lead to changes in brain circuit function and ultimately, behavior. MYT1L Syndrome is a rare monogenetic NPD caused by mutations in the *MYT1L* gene, leading to haploinsufficiency^1–4^. MYT1L is a critical transcription factor (TF) expressed in all neurons and required for neuronal maturation and thus healthy neurodevelopment^5–7^. Symptoms of MYT1L syndrome include language and motor delays, intellectual disability, behavioral diagnoses (including emotional dysregulation, Autism Spectrum Disorder; ASD, and Attention Deficit/Hyperactivity Disorder; ADHD, and obesity^4^) with no syndrome-specific treatments. Preclinically, MYT1L Syndrome mouse models have been successfully developed^5,8–11^, showing that *Myt1l* mutations reliably lead to similar behavioral alterations in mice^8,11^. For example, our patient-inspired (S710fsX) *Myt1l* haploinsufficient model of MYT1L Syndrome exhibited precocious neuronal differentiation, microcephaly, and numerous clinically reminiscent behavioral phenotypes^11^, and provided some mechanistic insights into the disorder. These behavioral phenotypes included increased locomotion in an open field as a measure of hyperactivity, impaired conditioned fear response, increased pup isolation ultrasonic vocalizations, increased socially submissive behaviors, and decreased motor strength and endurance^11,12^.

One of the most robust phenotypes in MYT1L Syndrome and a significant challenge for patients/families is hyperactivity and ADHD^3^, and this has had limited examination in mouse models. ADHD is an NPD characterized by persistent inattention, hyperactivity, and impulsivity^13,14^ and is associated with an elevated risk of learning and memory difficulties: previous meta-analyses identify that individuals with ADHD have deficits in working memory and executive function^15–17^. Furthermore, studies indicate that children with ADHD show a deficiency in reinforcement and reversal learning. However, they suggest this is due to disruptions in working memory rather than the ability to learn and acquire the task^18,19^. Hyperactivity can also influence feeding, being associated with fragmented eating, including irregular meal timing and increased grazing^20^. Consistent with MYT1L Syndrome patients, analyses so far revealed *Myt1l*-Het mice display hyperactivity in the open field and activity locomotion tasks, startle boxes, and across social operant tasks^9,11^. However, these mice retain normal phenotypes across spatial learning and memory. Here, we focus specifically on examining the most experimentally tractable aspects of any ADHD-like phenotype: the relationships between hyperactivity, meal patterning, and non-fear-based associated learning and memory deficits in *Myt1l*-Het mice.

Another challenge is affiliating such phenotypes with specific regions and cells in the brain, and determining the circuits most impacted by *MTY1L* mutation. Further, like many models of NPD, most molecular studies for MYT1L have focused on the cortex^8,9,11,21^. For example, our previous single-cell RNA-seq (scRNA-seq) profiled the developing prefrontal cortex at three developmental time points (E14, P0, and P21)^22,21^. Notably, this identified robust gene dysregulation that most profoundly affected excitatory glutamatergic neurons. It also found MYT1L was disproportionately a repressor, and multiple studies proposed significant shifts in cell-type proportions / deep layer phenotypes^8,21,22^. Another study measured whole-brain gene expression over developmental ages and found an ASD-like transcriptome in a different *MYT1L* mutation model^10^. Finally, we previously characterized the transcriptome of the hypothalamus in the context of feeding, reproductive, and social behaviors^23,24^. Yet, the dysregulated activity and learning symptoms could quite plausibly emerge from outside these regions. Currently, there is a limited survey on MYT1L’s role in additional brain regions, even though MYT1L is expressed across the entire brain. For example, the amygdala is essential for “fight or flight” responses that are particularly relevant to emotional dysregulation observed in MYT1L patients, but it has not been explored. Together, this motivates a broad systematic survey of both a variety of brain regions to determine the greatest impact of *MYT1L* mutation lies, and how that associates to behavioral features. Notably, we recently showed that collecting high numbers of samples with matched molecular and behavioral data can allow associations across these levels for social motivation,^24^ but the generalizability of the approach is not established, nor did we find associations for activity or individual level feeding.

Recently, the advent of single-cell-resolution spatial transcriptomics platforms (e.g., MERFISH, Xenium) has allowed profiling of gene expression in intact tissues during development, aging, and disease states, allowing for larger numbers of single-cells across regions, albeit measuring fewer transcripts than single cell/nucleus (sc/sn)RNA-seq^25,26^. Higher cell number, spatial resolution across refined structures^27^, and better control of dissection could provide a more sensitive measure of cell proportions than snRNASeq and pinpoint specific locations of disruptions, while still capturing some transcriptomic information. Therefore, we use a combination of single-cell and spatial transcriptomics platforms to examine *Myt1l* mutation consequences across nine major brain regions in parallel: hypothalamus, caudate putamen, cortical subplate, hippocampal formation, isocortex, olfactory areas, pallidum, striatum-like amygdalar nuclei, and thalamus. This enables us to both benchmark the relative sensitivity of the two platforms for cell proportion and differential gene expression, but also examine the potential to associate hyperactivity, learning, and feeding behaviors with specific molecular features in the context of a robust NPD that alters these behaviors in humans. Specifically, we implemented sex- and genotype-balanced, behavioral, single-cell, and spatial transcriptomic data from 52 mice. We found hippocampal, corticothalamic, striatal, and amygdalar transcriptomic dysfunction in MYT1L haploinsufficient mice, and that MYT1L haploinsufficient mice perform worse at reinforcement-learning-based tasks. Further, integrating across behaviors, we found an interconnected axis of activity, learning, and meal patterning. Finally, we explored continuous cell-type-specific gene-behavior relationships that could contribute to genotypic differences, highlighting that striatal D1 and D2 neurons could be playing a major role in determining this trait-like behavioral axis. In sum, this work provides a brain-wide, cell-type-resolved molecular map of MYT1L haploinsufficiency that potentially links transcriptional dysregulation to circuit and behavioral phenotypes.

## RESULTS

### MYT1L haploinsufficient mice exhibit home-cage hyperactivity in both the light and dark phase and impaired reinforcement learning

To further characterize haploinsufficient mice, we built on previous findings from our MYT1L Syndrome model. A sex- and genotype-balanced cohort (N=40) was run through a full behavioral characterization pipeline (**Fig. 1A**; Methods) designed for the Washington University Scalable Mouse Assay Center (WU-SMAC). WU-SMAC is an assay and data generation center for the NIMH SSPsyGene Consortium and aims to understand how numerous distinct genetic mutations linked to conditions like autism, schizophrenia, and intellectual disability affect the brain and behavior. These behavioral tasks were selected to characterize developmental disability-related behaviors, including ASD and ADHD-related behavioral axes. This included tests of home cage locomotion (BEAM monitoring), reversal learning^28^ (Bandit 100-0, Bandit 80-20), feeding and meal patterning, and motivation. Following two weeks of in-home-cage tasks, these mice went through a short assessment of individual behavior patterns and social interactions scored from video via DeepLabCut and SIMBA^11,12^, each described in detail below.

**Figure 1.**
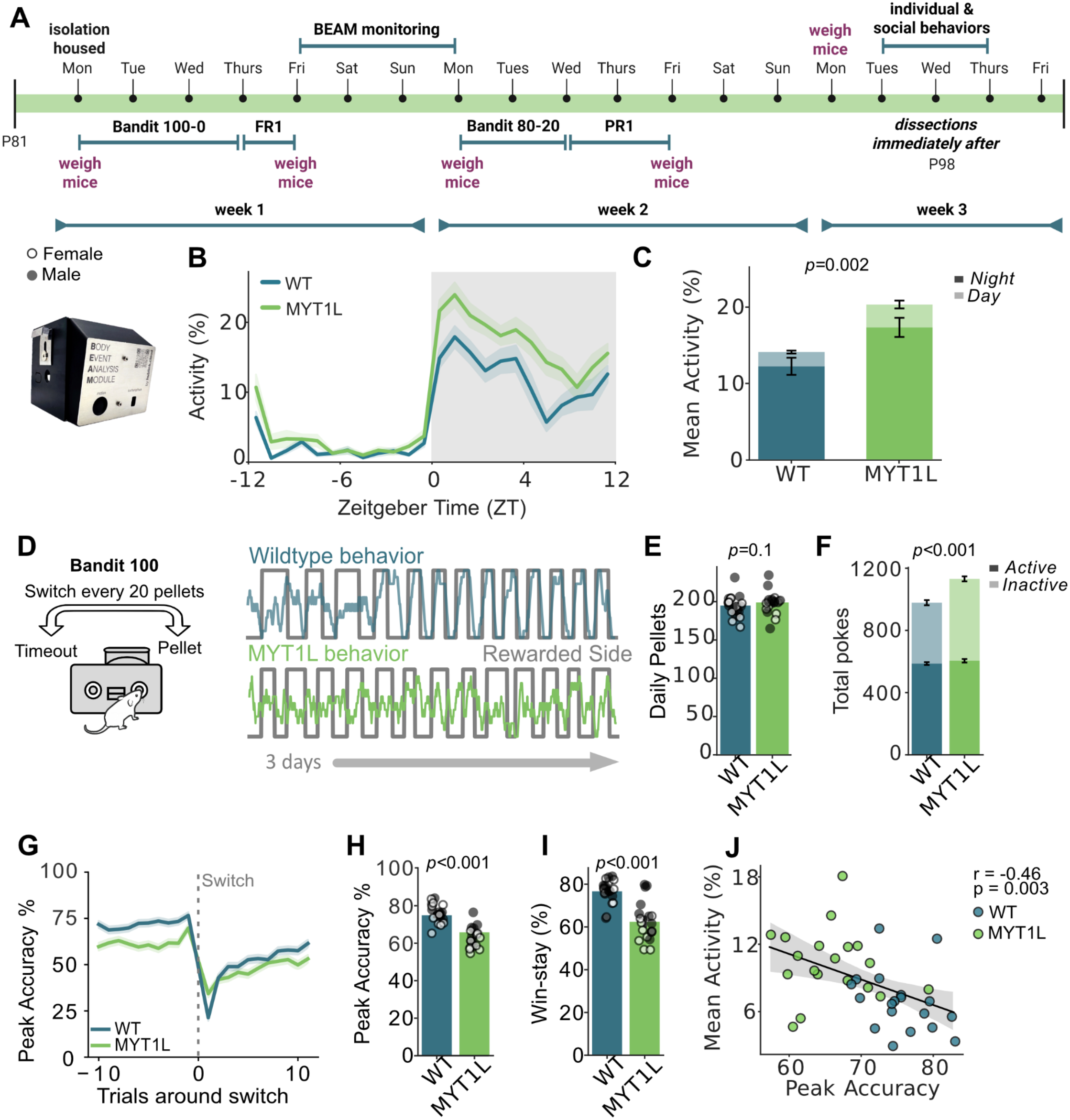
MYT1L haploinsufficient mice are hyperactive in the home cage and have a deficit in reversal learning. **A.** Timeline of the 3-week WU-SMAC behavioral testing protocol. **B, C.** Average 24-hour activity measured over 48 hours (**B**) and quantified total 24-hour activity (**C**) Height of the bars represents mean % activity, split by dark or light phase. *Myt1l-*Het green, Wild-type teal, and shading represents lights off: dark, lights on: light. Mean activity, Night: WT = 12.20 ± 1.12%, *Myt1l*-Het = 17.3% ± 1.25% *p* = 0.009, Day: WT = 1.87 ± 0.2%, *Myt1l*-Het = 3.0% ± 0.531% *p* = 0.05, effect of genotype F(1,35) = 10.7, p = 0.002, effect of genotype x day/night F(1,35) = 9.4, p = 0.004. Effect of sex F(1,35) = 8.6, p = 0.006. **D**. Schematic of the FED3 device and Bandit 100-0 task. **E.** Daily pellets consumed (Female open circles; male closed circles) WT = 193 ± 3, *Myt1l*-Het = 198 ± 3, F(1, 35) = 0.92, *p* = 1.0. **F.** Total pokes (active pokes: dark, inactive pokes: light) Genotype x Poke type interaction (F(1,35) = 23.32, p < 0.0001, Mean total pokes: WT = 978 ± 21 MYT1L = 1132 ± 23, F(1, 35) = 19.92 *p* < 0.001, Post hoc Inactive pokes: WT = 392 ± 16 *Myt1l*-Het = 527 ± 16, *p* < 0.001. **G.** Accuracy (%) across the 10 trials before and after a switch, split by genotype. **H.** Quantified peak accuracy (%) during the Bandit 100-0 task, WT = 74.8% ± 1.1%; *Myt1l*-Het = 65.7% ± 1.3%, effect of genotype F(1, 35) = 28.42, *p* < 0.001. **I.** Average win-stay percentage. WT = 76.4% ± 1.2% *Myt1l*-Het = 62.2% ± 2.1%, effect of genotype F(1, 35) = 35.47 *p* < 0.001. Effect of sex F(1,35) = 6.1 p =0.074 **J.** Correlation of 48 hour locomotion activity and peak accuracy in the Bandit 100 task, Pearson’s r = −0.46, p = 0.003.

Multiple prior reports have revealed hyperactivity in novel environments in mice with mutations in the MYT1L gene, but this phenotype has not been examined across multiple days in the home-cage. We found that the *Myt1l* Heterozygous (*Myt1l*-Het) mice exhibited higher levels of activity across the 48 hour home-cage test and this was significant both in the active and inactive phase post hoc (**Fig. 1B,C**). Across both genotypes, females were more active than males, consistent with prior literature. We did not observe changes to diurnal rhythms, however. This indicates the hyperactivity in *Myt1l*-Het mice is a persistent aspect of their behavior, and not limited to novel exploratory environments.

We next used a two-armed Bandit task to test if MYT1L haploinsufficient mice had a deficiency in reversal learning^28^. This task was completed with an in-cage FED3 device over three days, with all food earned from this task. The FED3 was programmed such that one nose poke port (active) resulted in a pellet 100% of the time, whilst the other (inactive) resulted in a 10-second time-out. After every 20 earned pellets, the outcome of each port switched (**Fig. 1D**). Therefore, to efficiently earn pellets, mice need to keep track of which port delivered a pellet. We found that the number of pellets taken did not differ between groups (**Fig. 1E**), this was still true after correction for body weight (S2F) and no mice had to be excluded for not earning enough pellets to maintain their body weights. However, *Myt1l*-Het mice had an increase in total pokes and there was an interaction between genotype and poke type (active/inactive) (**Fig. 1F**). Post hoc analysis determined *Myt1l*-Het mice had significantly more inactive pokes yet with no change in active poke number (**Fig. 1F**). This high number of pokes corresponded to a reduced accuracy in *Myt1l*-Het mice (**Fig. 1G, H**), and a decrease in their probability of “win-stay” trials (**Fig. 1I**). No effects of sex were observed in this task. This pattern of behavior led us to hypothesize that hyperactivity in *Myt1l*-Het mice drives down their accuracy on the Bandit task by increasing exploratory behavior, which results in high numbers of inactive pokes in this task. To test this, we correlated the performance on the Bandit task with 48-hour activity levels, noting a significant negative correlation (**Fig. 1J**). This supports our hypothesis and suggests a behavioral mechanism for how hyperactivity in *Myt1l*-Het mice can lead to performance deficits in learning tasks.

To determine whether uncertainty in task outcomes could exacerbate this phenotype, we analyzed the mice on a probabilistic version of the Bandit task, where the probability of a pellet being delivered in the active port was 80%, and the inactive port was 20%. We again observed lower accuracy and more total pokes in *Myt1l*-Het mice compared to wild-type in this task males, regardless of genotype, trended towards a significant increase in accuracy (**Fig. S1**). Again we noted a significant correlation between 48 hour activity levels and performance on the 80:20 Bandit task (**Fig. S1F**). Finally, we asked whether there were interactions with accuracy and sex in both Bandit tasks, and found that there were none (**Fig. 1, S1F**).

To determine whether hyperactivity in *Myt1l*-Het mice is associated with more total pokes and exploration on a task without switching, we analyzed a fixed ratio 1 task where the left nose poke results in a pellet and the right nose poke is inactive. (FR1; **Fig. 2**). Contrary to our hypothesis, total pokes were not different between *Myt1l-*Het and wild-type (WT) mice (**Fig. 2A**), and there were no differences in the active or inactive pokes. *Myt1l-*Het mice took fewer pellets from the device, however, after correcting for body weight this was no longer significant (**Fig. 2B, S2**). Female mice weighed less than males across both genotypes and took fewer pellets, again this was no longer significant after correction for body weight (**Fig S2**). We also analyzed the meal patterns of WT and *Myt1l-*Het mice on this task. Interestingly, *Myt1l-*Het mice consume a smaller proportion of their pellets within meals (<60 s between pellets) compared to WT mice (**Fig. 2B,C**), suggesting the *Myt1l-*Het mice “graze” more in both day and night. Importantly, the speed of consumption within a meal (within-meal interpellet interval) was not different between WT and *Myt1l*-Het mice (**Fig. 2C,D**), and retrieval time was not different (**Fig. S3C**), suggesting no chewing, swallowing, or feeding-related motoric impairments in these mice. Furthermore, no sex differences were observed in the meal metrics of this task. To determine whether the grazing phenotype related to the hyperactivity in *Myt1l-*Het mice we performed a correlation and identified a significant moderate positive correlation between activity of mice and the % of grazing pellets (**Fig. 2E**). Furthermore, we identified a significant strong negative correlation between grazing pellets and accuracy on the Bandit 100 task (**Fig. 2F**). This suggests the activity, accuracy and grazing phenotype of a mouse are interrelated phenotypes.

**Figure 2.**
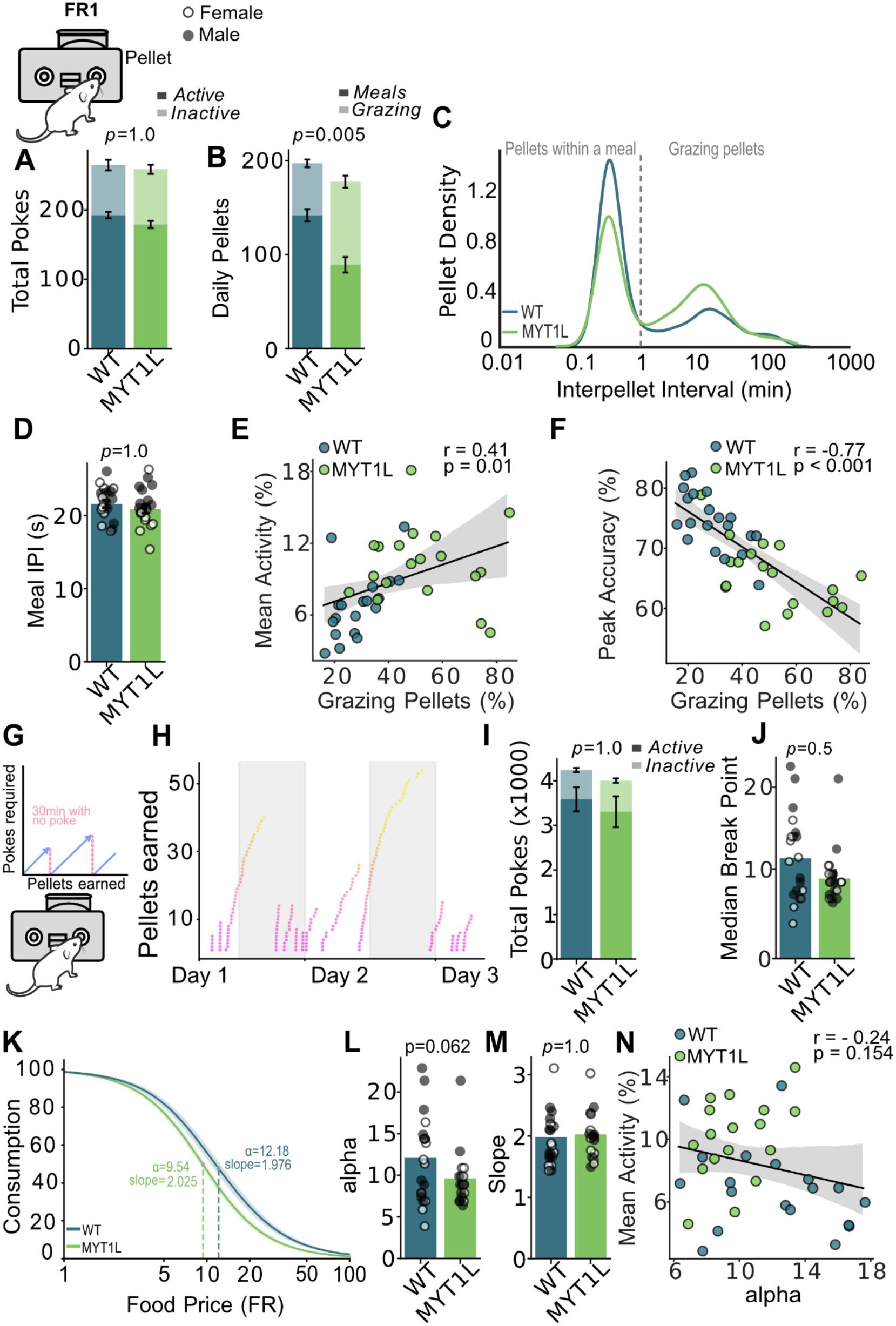
MYT1L haploinsufficient mice exhibit an increase in grazing behavior, which strongly correlates with accuracy. **A.** Total pokes on the FR1 task, split by *Myt1l*-Het (green) and WT (teal) (active pokes: dark and inactive pokes: light). WT = 265 ± 7 *Myt1l*-Het = 259 ± 8 Effect of genotype F(1, 36) = 0.25, *p* = 1.0. **B.** Daily pellets within meal: dark and grazing: light. Interaction between genotype and pellet type F(1, 36) = 25.10; *p* < 0.001; Post Hoc within-meal WT = 71.6% ± 2.1%; *Myt1l-*Het = 49.5% ± 3.9%; p = 0.001. **C.** Pellet density plotted over inter-pellet interval in minutes. **D.** Within-meal inter-pellet intervals (Females open circles; males closed circles). WT = 21.7 s ± 0.5 s; *Myt1l*-Het = 21 s ± 5.9 s; effect of genotype F(1, 36) = 0.78, *p* = 1.0. **E.** Correlation between 48 hour activity and % of grazing pellets Persons r = 0.41, p = 0.01. **F.** Correlation between accuracy on the Bandit 100 task and grazing pellets Persons r = −0.77, p < 0.001. **G.** Schematic of the progressive ratio task. **H.** Example plot of pellets earned over the 3-day progressive ratio (PR) task**. I.** Total pokes over the PR task active: dark, inactive: light, WT = 4241 ± 287; *Myt1l-*Het = 4003 ± 375 effect of genotype F(1, 35) = 0.26, *p* = 1.0. **J.** Median breakpoint. WT = 12 ± 1.17; *Myt1l-*Het = 9.6 ± 0.76 effect of genotype F(1, 35) = 2.85, *p* = 0.5. **K.** Demand curve representing the consumption by food price in the PR task. **L, M.** Alpha (L) WT = 12.2 ± 0.83, *Myt1l*-Het = 9.5 ± 0.47 effect of genotype F(1, 34) = 6.97 *p* = 0.062 and slope (M) of the PR task. **N**. Correlation between PR alpha and BEAM mean activity.

Finally, to test whether *Myt1l*-Het mice had decreased perseverance or motivation for food, we ran a home-cage resetting progressive ratio task for 48 hours^29^, in the task the pokes required to get pellets increased by one for each pellet earned. This progressive ratio resets after 30 mins of no nosepokes (**Fig. 2G**). *Myt1l*-Het and WT mice earned similar amounts of pellets from similar numbers of total pokes (**Fig. 2H, I**). Breakpoints were not different between *Myt1l*-Het and WT mice (**Fig. 2J).** We modeled the PR task as a demand curve by plotting the pellets earned at each ratio^30^ (**Fig. 2K**). Here, the alpha parameter measures cost elasticity, and trended towards a decrease in the *Myt1l*-Het mice with no change in slope (**Fig. 2L, M**). This may suggest a slight increase in cost sensitivity in *Myt1l*-Het mice. To determine whether activity also influences the performance on this task we ran a correlation between the PR alpha and BEAM activity and identified no relationship (**Fig. 2N**). In addition, no sex differences were observed in this task. Overall, this suggests that the differences in accuracy and meal patterning on other tasks do not relate to a difference in perseverance or motivation for food.

The WU-SMAC pipeline also included two other analyses of individual behavior patterns and social interactions that may expand on prior findings showing an impact of MYT1L haploinsufficiency on repetitive behaviors and sociability^11^. Previously, our team observed an increase in repetitive jumping behavior in female *Myt1l*-Het mice with no difference in grooming levels in a one-hour open field assay. Here, we again observed comparable levels of grooming in WT and *Myt1l*-Het mice (**Fig. S4A**), but did not observe a significant increase in jumping in *Myt1l*-Het females (**Fig. S4B**)–albeit this was a shorter duration task. We had previously observed subtly altered sociability in *Myt1l*-Het mice in the social approach test. To expand our evaluation of social behaviors in *Myt1l*-Het mice, here we examined full contact social interactions during a ten-minute bout with a novel age- and sex-matched stimulus mouse. No differences in total anogenital sniffs initiated by either the experimental (**Fig. S4C)** or stimulus mice were observed (**Fig. S4D**). In addition, comparable numbers of nose-to-nose sniffs and mutual (simultaneous nose-to-anogenital area) sniffs were observed between genotypes (**Fig. S4E-F**). Thus, in contrast to their homecage performance, our *Myt1l*-Het mice exhibited broadly typical behaviors on these two assays.

### Comprehensive evaluation of >500,000 nuclei across six brain regions highlight substantial disruptions to the limbic system

Given our model recapitulates phenotypes related to challenges for MYT1L patients with hyperactivity and learning, we next sought to leverage dual cutting-edge transcriptomic techniques (snRNA-seq and spatial transcriptomics) to address the molecular underpinnings of these behaviors. We focus on three questions: 1) Do the transcriptional consequences of *Myt1l* haploinsufficiency described through adolescence persist into adulthood, and in which cell types? 2) Is the cortex actually the most disrupted brain region, and thus most likely relevant to clinical symptoms? 3) What is the relative sensitivity of spatial vs. snRNA-seq platforms for associating cell proportions and gene expression to behavior? To investigate these, we gathered sex- and genotype-balanced, single-cell transcriptomic data from 32 adult (P60-98) mice, 20 of which were included in the comprehensive behavioral pipeline (**Fig. 3A**). Nuclei were isolated from frozen coronal sections, for 10x Genomics Flex probe-based assay, with adjacent sections saved for Xenium spatial transcriptomics. We chose to perform both single-cell/nucleus transcriptomics (snRNAseq) and spatial transcriptomics to leverage both the wide number (∼18,000 targeted by probe set) of genes detected by snRNAseq for pathway discovery and, also assess the 2D cell type organization and greater cell numbers and sensitivity of the 10X Xenium spatial platform (n = 24 sections; **Fig. 4**). The latter further enables us to assess whether previous findings of overproduction, mis-migration, or mis-specification of cortical neurons at P21 are transient or resolved by adulthood. Because a single coronal plane at this level contains cortex, hippocampus, the tail of the striatum, amygdala, thalamus, and hypothalamus, this design allows regions to be directly compared within the same animals. **Supplementary Table 1** summarizes sample sizes for each assay, as well as data types available for each sample.

**Figure 3.**
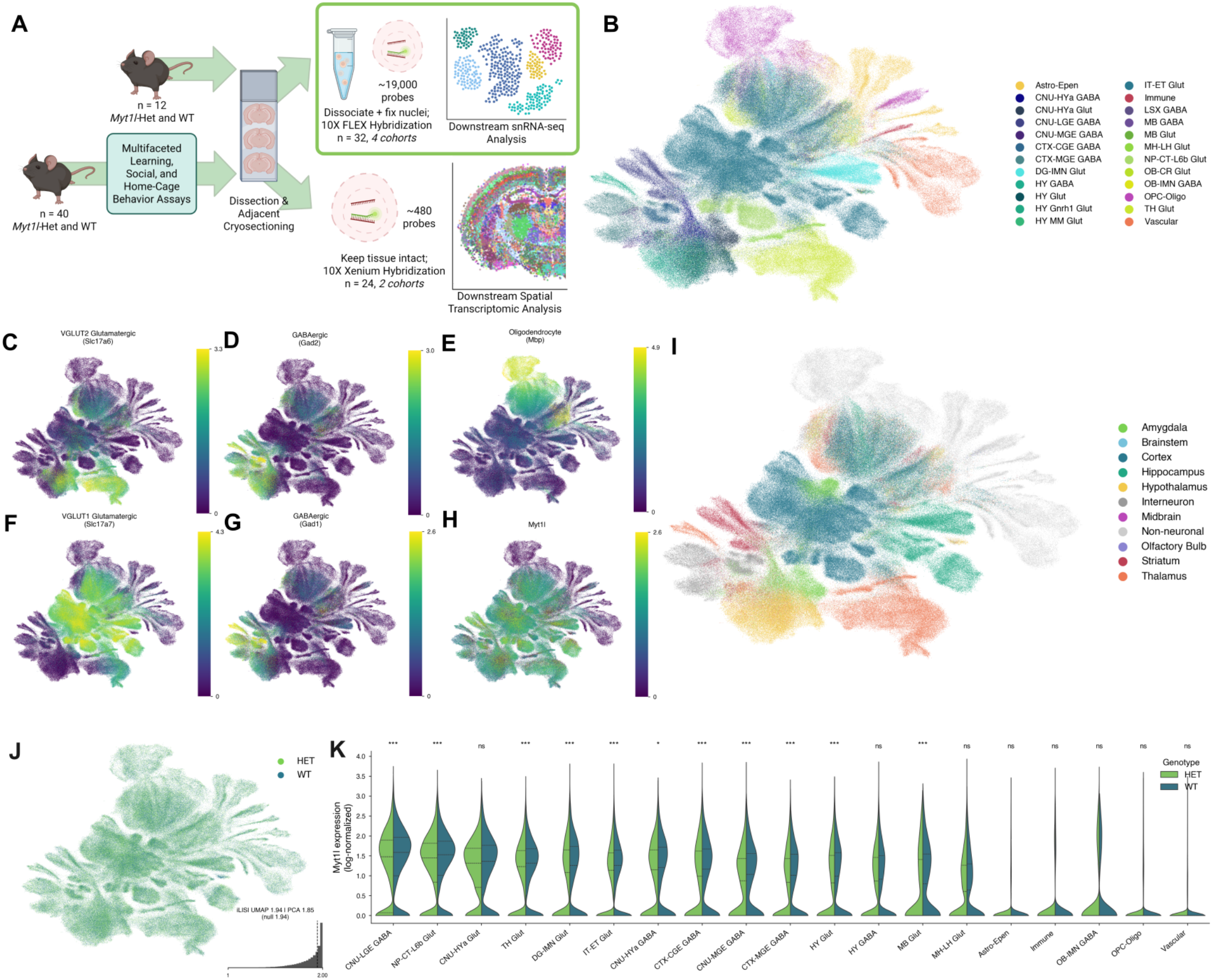
>506,000-nucleus RNA-sequencing dataset from coronal sections encompassing six major brain regions from *Myt1l-*heterozygous mice and matched controls. **A.** Overview schematic of our transcriptomic study workflow, highlighting the snRNA-seq data generation and analysis. **B.** Uniform manifold approximation projection (UMAP) for all single-nucleus samples annotated with the Yao et al. 2023 Allen Brain Cell Atlas cell class. **C-H.** Representative UMAPs showing canonical cell type marker genes for glutamatergic (C, D), GABAergic (E, F), and glial (G) cell markers, and *Myt1l* expression (H). Purple denotes low expression, while yellow indicates the highest relative expression for that gene. **I.** UMAP colored by predicted brain region, derived from ABC subclass annotation keywords. **J.** UMAP colored by sample genotype, iLISI is integrated local inverse simpson index. **K.** Myt1l expression across simplified cell classes split by genotype; stars denote statistical significance according to the Wilcoxon rank-sum test (*** p < 0.001, ** p < 0.01, * p < 0.05, n.s. is p > 0.05). Abbreviations: Glut, Glutamatergic neurons; GABA, GABAergic neurons; IT-ET, Intratelencephalic-Extratelencephalic; NP-CT-L6b, Near-Projecting cortical layer 6b; OB-CR, Olfactory Bulb Cajal-Retzius cell; DG-IMN, Dentate Gyrus immature neuron; CTX, Cerebral cortex; CGE, caudal ganglionic eminence; MGE, medial ganglionic eminence; CNU, Cerebral Nuclei; LGE, lateral ganglionic eminence; LSX, Lateral septal complex; HYa, anterior Hypothalamus; HY, Hypothalamus; MH-LH, Medial/Lateral habenula; TH, Thalamus; MB, Midbrain

**Figure 4.**
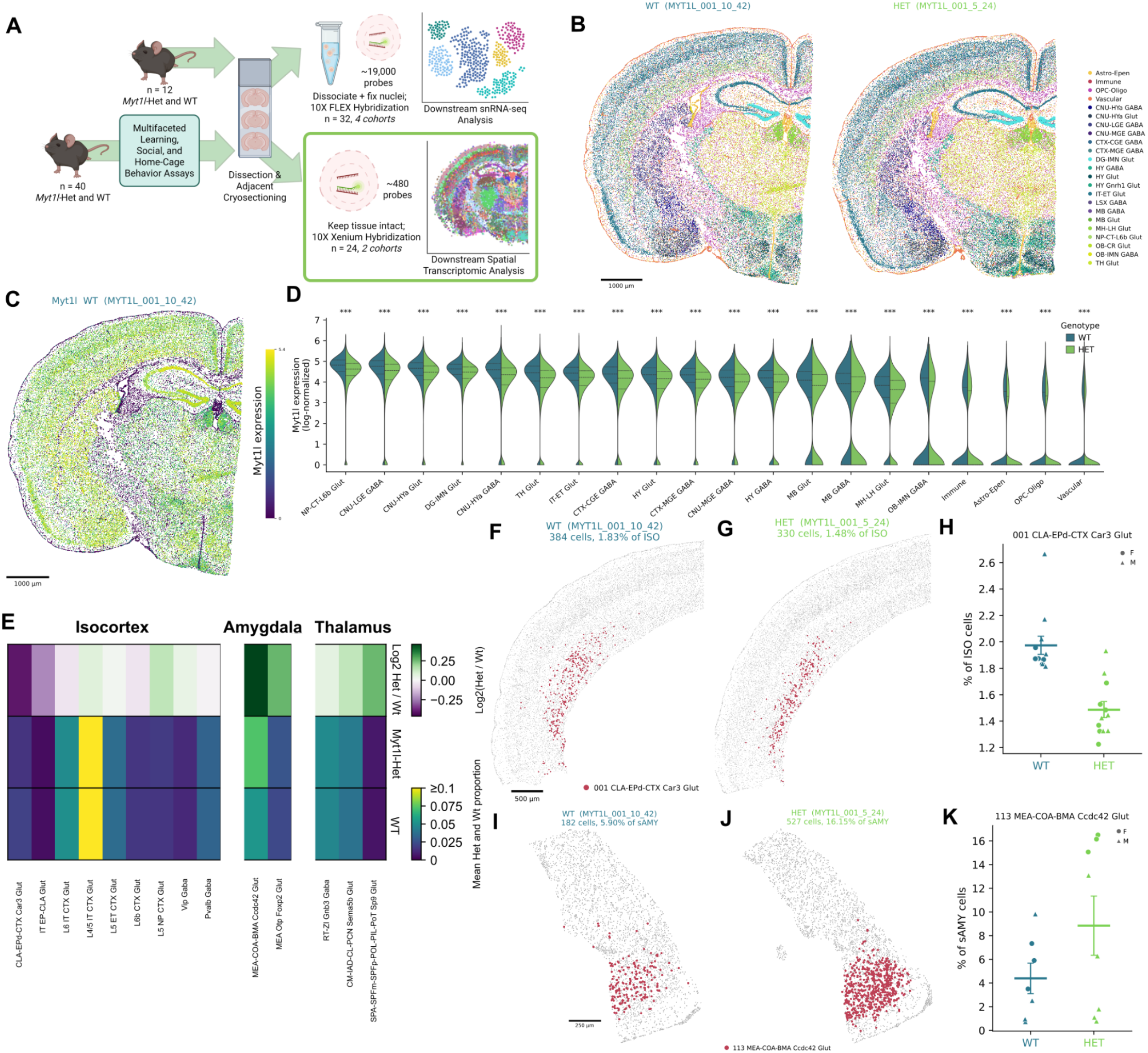
Spatial transcriptomic analysis of >1.6 million cells reveals *Myt1l* haploinsufficiency causes differing subclass proportions in isocortex, amygdala, and thalamus. **A.** Overview schematic of our transcriptomic study workflow, highlighting the spatial transcriptomic data generation and analysis. **B.** Representative WT and HET brain slice images encompassing hypothalamus (HY), caudate putamen (CP), cortical subplate (CTXsp), hippocampal formation (HPF), isocortex (ISO), olfactory areas (OF), pallidum (PAL), striatum-like amygdalar nuclei (sAMY), and thalamus (TH), colored by Allen Brain Cell Atlas cell class. Scale bar = 1000 um. **C**. Myt1l expression in a WT mouse brain. **D**. Violin plots comparingMyt1l expression in hets and WT samples; stars denote statistical significance according to the Wilcoxon rank-sum test (*** p < 0.001). **E.** All credible/significant (FDR < 0.01) scCODA results across regions, colored by logFC (green, higher in hets; purple, lower in hets). **F-G.** 001 CLA-Epd (claustrum, endopiriform nucleus, dorsal part) CTX Car3 Glut subclass highlighted red in isocortex in representative WT (F) and HET (G) samples. Other cell types are represented in gray. **H.** Quantification of 001 CLA-Epd CTX Car3 Glut cell counts for each animal, split by genotype. **I-K.** Representative WT and HET samples (I,J) and all samples quantifying 113 MEA-COA-BMA Ccdc42 neurons (red) in the amygdala (K).

Following sequencing, alignment, demultiplexing, and basic quality-control filtering, we collected 537,964 single nuclei from 32 mice (n=16 *Myt1l*-Het and n=16 WT, balanced for sex). Samples were processed in four cohorts (Cohorts 1-4); cohort and sex were included as covariates in all downstream models. After ambient RNA correction (SoupX) and consensus doublet removal, we retained 16,571 genes and 506,745 nuclei (median 15,006 per mouse, median 2,826 genes and 5,259 UMIs per nucleus, **Fig. S4**). All single-nucleus samples were programmatically annotated using MapMyCells^31^ with the multi-level Yao et al. 2023 Allen Brain Cell Atlas^32^ labels, showing that we captured the majority of expected cell types across these regions (n=24 classes, n=234 subclasses, **Fig. 3B**). To confirm automated cell type annotations, we manually examined cell classes with canonical cell type marker genes for glutamatergic (*Slc17a7, Slc17a6*; **Fig. 3C, D**), GABAergic (*Gad1, Gad2*; **Fig. 3E, F**), and glial (e.g., *Mbp*; **Fig. 3G**) cell markers. As expected, *Myt1l* was expressed only in neuronal cell populations (**Fig. 3H**), supporting established data that MYT1L is a neuron-specific transcription factor.

Next, to explore the dataset to a greater extent, we inferred which regions nuclei were derived from based on subclass labels, and saw all expected regions from our cortical sections from ∼1.5 mm minus Bregma (**Fig. 3I**). Region was inferred from subclass identity, so pan-regional interneurons and non-neuronal nuclei were not assigned to a region. Upon examination of the PCA/UMAP embeddings with integrated local inverse Simpson index (iLISI), we saw relatively even mixing by genotype (PCA/UMAP iLISI = 1.85/1.94, **Fig. 3J**) and sex (PCA/UMAP iLISI = 1.83/1.93, **Fig. S5**), and cohort after bbknn^33^ integration for batch effect removal (PCA/UMAP iLISI = 1.05/2.08, **Fig. S5**). To determine whether individual samples or genotypes drove any major gain or loss of cell-class proportions, we compared cell-class proportions per sample, split by wild-type and *Myt1l* heterozygous. We did not observe significant cell proportion effects using snRNAseq (**Fig. S7**), however, regional variability in nuclei recovery during slide scraping can be high, motivating on-slide Xenium analyses (below). We also confirmed that *Myt1l* expression is significantly lower across almost all (11/14) neuronal cell classes in *Myt1l*-Het animals compared to WT controls (Wilcoxon rank-sum test, **Fig. 3K**). Overall, this collection should enable detailed analyses of the molecular consequences of *MYT1L* mutation, discussed further in **Fig. 5**.

**Figure 5.**
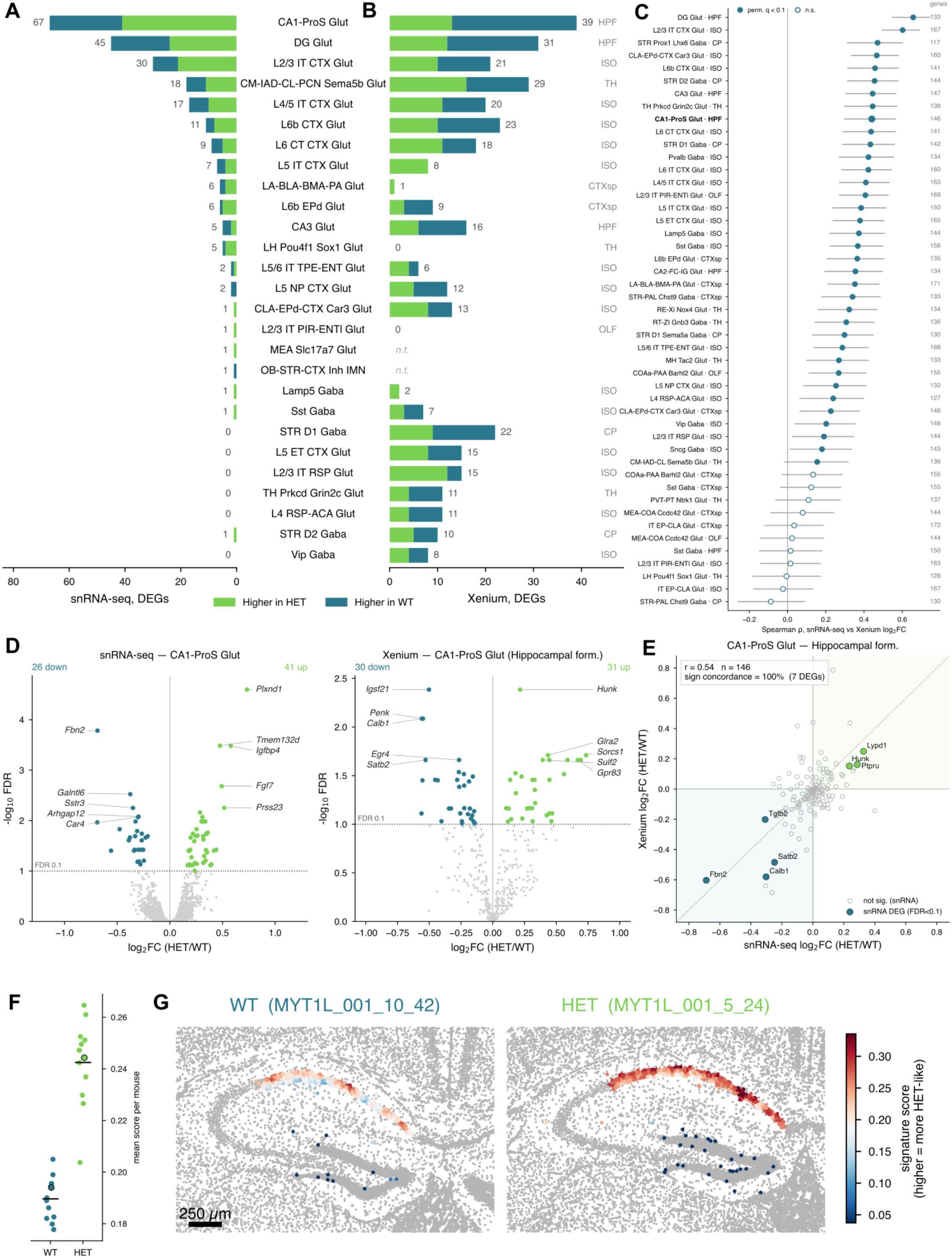
*Myt1l* haploinsufficiency selectively dysregulates gene expression in glutamatergic projection neurons of limbic, cortical, and intralaminar thalamic circuits across data modalities. **A-B.** Number of significantly (FDR < 0.1) differentially expressed genes (DEGs) for the top Allen Brain Cell Atlas subclasses between *Myt1l-*Het and WT in both snRNA-seq (**A**) and Xenium (**B**) spatial transcriptomics. Green = higher in *Myt1l*-Het, blue = higher in WT. **C.** Dot plot showing spearman’s rho for a given cell type between snRNA and spatial, with number of genes (right) indicating the number of genes shared between both spatial panels and single-nucleus data that were testable in that cell type. Circles are colored if q < 0.1 for permutation. Some subclass labels are shortened for space. **D**. Volcano plot for snRNAseq (left) and Xenium (right) showing DEGs in CA1-ProS Glut neurons. **E.** CA1-ProS Glut neurons by differential expression effect size in both snRNA and Xenium, with shared significant genes highlighted. **F**. Mean signature score per mouse; circled points are the sections shown in G. **G**. CA1-ProS neurons in representative WT and *Myt1l-*Het Xenium sections, colored by snRNA-seq–derived CA1-ProS signature score (smoothed over 15 nearest CA1-ProS neighbors for display; centered on the WT mean). Other cells in grey; sections shown are those closest to their group medians).

### Highly sensitive spatial transcriptomics from 1.6 million cells identifies differential cell-type proportions across multiple regions between Myt1l-heterozygous mice and controls

Our previous work identified overproduction, mis-migration, or mis-specification of neurons in *Myt1l*-Het mice during development (e.g., elevated cells with Medium Spiny Neuron (MSN) markers in cortex^21^). To test whether these changes persist into adulthood or resolve, and to screen for compositional changes across brain regions, we performed Xenium spatial transcriptomics, which measures cell composition and gene expression *in situ* (**Fig. 4A, B**). Xenium technology allows researchers to pre-select 480 genes to probe, for which we used two probe sets (**Supplementary Files 1, 2 and 3**) during the course of our studies. These probe sets were rigorously designed to include known cell type marker genes, WU-SMAC genes, activity related genes, and genes useful for manual region annotation (**Methods**). After preprocessing and QC, we recovered a total of 1,694,044 cells from 24 sections across 2 cohorts (**Fig. S10**). We first asked whether *Myt1l* expression is still present in neurons across all regions. In agreement with **Fig. 3H**, *Myt1l* expression is present in neurons across regions in a WT mouse brain (**Fig. 4C)**. Next, when we compared *Myt1l* expression in *Myt1l*-Het and WT samples (**Fig. 4D**), as with **Fig. 3K**, we found *Myt1l* significantly lower (p < 0.001, Wilcoxon rank-sum test) in *Myt1l*-Het in all cell classes. Finally, we saw broad molecular and regional organization of the brain being very similar to WT mice, indicating that there is no class-level complete loss or gain of coarse cell types in adult mouse brains (**Fig. S9**).

However, we previously found that MYT1L causes some subtle but significant shifts in finer neuronal subclass-level proportions in the cortex across developmental ages^21^. Therefore, we tested the hypothesis that *Myt1l* haploinsufficiency consistently disrupts cell proportions with the Bayesian compositional model scCODA^34^ to identify changes in subclass proportions between *Myt1l-*Het and WT, excluding subclasses shown to be highly variable in bootstrapped WT x WT comparisons (see methods). All significant (credible; FDR<0.01) scCODA results across regions included neuronal subclasses from the isocortex, striatal-like amygdalar nuclei, and thalamus (**Fig. 4E**). The deep-layer pattern differed from that at P21, when *Myt1l*-Het cortex contained more L6 CT, L6 IT and L6b neurons: in the adult, we only observed significant increases in L5 NP and L4/5 IT neurons. The most perturbed (by effect size) cell subclass was CLA-Epd (claustrum, endopiriform nucleus, dorsal part) CTX Car3 Glut neurons, with a marked reduction in *Myt1l-*Hets (log2FC -0.33, scCODA credible, **Fig. 4F-H**). These cells are particularly interesting in the context of autism, as they have high oxytocin receptor expression and may be related to impairments in social learning^35–37^ and exploratory behavior^38^. We also observe a mean increase in two subclasses of MEA glutamatergic cells in the medial amygdala (MEA-COA-BMA Ccdc42 and MEA Otp Foxp2, scCODA credible, **Fig. 4I-K**) which may lead to limbic overactivity and could be relevant to clinical presentations of MYT1L Syndrome, where emotional dysregulation is a common and impactful symptom for patients and caregivers. However, there is a wide spread in the *Myt1l-*Hets, suggesting an inconsistency in their production across individual animals.

Previous work from our group exposed a potential increase in striatal-like GABAergic cell markers in the cortex^21^. So, in our spatial data, we quantified striatal MSNs (STR D1 Gaba, STR D2 Gaba and STR D1 Sema5a Gaba) in *Myt1l*-Het mice compared WT, but did not find significant effect (odds ratio 0.79, 95% CI 0.46–1.35, p = 0.37; n = 12 per genotype; **Fig. S11A**). We next quantified neurons expressing *Ppp1r1b*, which encodes DARPP-32 - the classic marker of MSNs, independent of cell type annotation, in the cohort whose panel included this gene (n = 6 per genotype). *Ppp1r1b*+ neurons (≥2 transcripts) were indeed more frequent in the deep layers of *Myt1l*-Het isocortex (23.8% of deep-layer neurons versus 20.1% in WT; odds ratio 1.24, 95% CI 1.11–1.39, p = 0.0015; **Fig. S11B,C**), with no significant difference in upper layers (22.6% versus 20.6%; odds ratio 1.13, 95% CI 0.91–1.41, p = 0.23). The great majority of Ppp1r1b+ neurons were annotated as cortical glutamatergic subclasses, chiefly L4/5 IT, L6 CT and L2/3 IT, in similar proportions in both genotypes (**Fig. S11D**).

### Myt1l haploinsufficiency selectively dysregulates gene expression in glutamatergic projection neurons of limbic, cortical, and midline thalamic circuits

Prior transcriptional profiles of *Myt1l* haploinsufficiency varied by age, region, and by cell type^11,21,24^, and thus it is unclear if any of those changes relate to adult-measured behavioral alterations. Thus, we assessed global transcriptome changes between *Myt1l*-Het and WT mice across cell types and regions using both the snRNA and spatial transcriptomics data (**Fig. 5A, B**, **Table 1**). The snRNAseq provides a transcriptome-wide view, but has potential batch variability to contend with, while the spatial provides higher cell count and better measurement precision, albeit measuring from a lower number of genes. For both, to address data sparsity, we pseudobulked cell counts for each gene in each cell subclass per sample and performed differential gene expression analysis.

**Table 1.** Altered behaviors in *Myt1l* haploinsufficient mice and associated molecular phenotypes.

| **Behavioral assay** | ***Myt1l*-Het phenotype** | **Replicated gene-subclass correlations?** |
|---|---|---|
| BEAM home-cage activity | ↑ activity | N.S. |
| Feeding (FR1 grazing %) | ↑ grazing | STR D1 Gaba (7), CA1-ProS Glut (4), L4/5 IT CTX Glut (3), CA3 Glut (2), L6b CTX Glut (1) |
| PR demand alpha | No effect | DG Glut (13), Pvalb Gaba (1), RT-ZI Gnb3 Gaba (1) |
| Bandit 100:0 (deterministic) | ↓ accuracy | STR D1 Gaba (8), STR D2 Gaba (4), CA1-ProS Glut (3) |
| Bandit 80:20 (probabilistic) | ↓ accuracy | DG Glut (9), CA3 Glut (1), L6b CTX Glut (1), L4/5 IT CTX Glut (1) |

In total, in snRNA-seq, we identified 210 significant DEGs (FDR < 0.1) across 29 subclasses (**Fig. 5A**) predominantly in the hippocampus, cortex, thalamus, and amygdala. 33 genes are significant in two or more subclasses, with *Col12a1* and *Htr1a* each down in three. In Xenium spatial transcriptomics, we identified 138 significant DEGs (FDR < 0.1) across 47 subclasses and correlated effect size (**Fig. 5B, C**). Notably, across both analyses, the subclass with the most DEGs was hippocampal CA1-ProS glutamatergic neurons (nDEGs = 67 snRNA/39 Xenium, FDR < 0.1, **Fig. 5D**), and an additional 45 snRNA/31 Xenium DEGs were found in dentate gyrus (DG) neurons, supporting that at the transcriptional level, the hippocampus was the most strongly affected region by heterozygous loss of MYT1L (**Fig. 5A, B**). Compared with our previous findings^21^, the magnitude of transcriptional dysregulation in adult mouse brain tissue after development is lower than P21, with fewer differentially expressed genes (DEGs) in fewer cell types identified. This could reflect either lower MYT1L levels in adults, or increased sample-to-sample variation. Within the cortex, we also replicate previous findings identifying deep layer glutamatergic populations as the most transcriptionally perturbed within this region^21^. However, in snRNA data compared to spatial, we found that layer 2/3 neurons at this age, rather than deep layer neurons had the most transcriptional changes. Within snRNA-seq of cortical layer 6b EPd glutamatergic neurons, we do confirm *Ppp1r1b* as a differentially expressed gene upregulated in *Myt1l*-Hets, corroborating our previous findings and **Fig. S8**.

The fourth most abundant DEGs were in CM-IAD-CL-PCN Sema5b neurons (nDEGs = 18 snRNA/21 Xenium, FDR < 0.1), found in the central medial–interanterodorsal–central lateral–paracentral nucleus of the thalamus, and were also identified as dysregulated in our recent hypothalamus and adjacent thalamus work^24^. The amygdala, a brain region related to emotional regulation circuitry, had DEGs in pallium-derived (cortical-like) nuclei of the mouse amygdala (LA-BLA-BMA-PA glutamatergic neurons) which form core subcortical nodes processing socio-sexual and emotional/innate behavioral cues.

Another notable region of interest for *Myt1l* is the striatum^39^, where dopamine plays a key role in initiation of movement and reward seeking. In the spatial DEG data, we saw a high degree of agreement (**Fig. 5B**) with snRNA-seq for the brain regions and cell types with the most genotype-associated DEGs. Where there was a discrepancy in significant DEGs (e.g., STR D1 Gaba, STR D1 Sema5a Gaba), we found the direction and magnitude of effect was still concordant for the majority of neuronal subclasses, including those above (**Fig. 5C**). We also investigate these populations in more detail in **Fig. 6**. Thus, the higher precision of the Xenium platform may increase sensitivity, albeit with a smaller number of genes measured.

**Figure 6.**
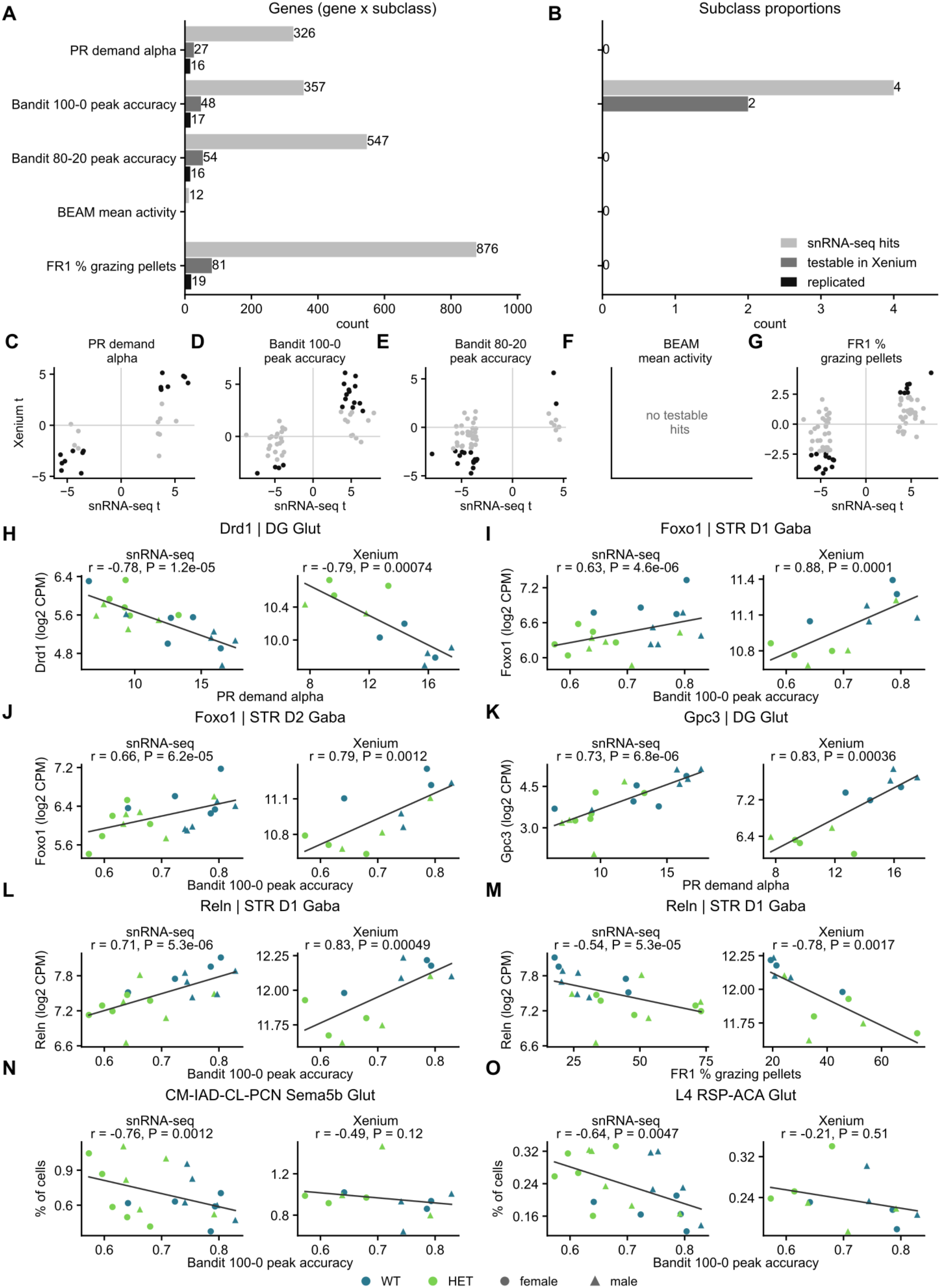
Genotype-related variation in behavior is associated with cell-type-specific gene expression and cell proportions. **A.** Gene x subclass and behavior correlations identified in snRNA-seq (light gray), testable in Xenium (dark gray), and replicated in both assays (black). **B.** Cell proportion and behavior correlations identified in snRNA-seq (light gray), testable in Xenium (dark gray), and replicated in both assays (black). **C-G.** Testable (gray) and replicated (black) correlations in snRNA-seq vs Xenium t-statistics. Behaviors are as follows: **C.** Progressive ratio demand alpha, **D.** Bandit 100-0 Peak accuracy, **E.** Bandit 80-20 Peak accuracy, **F.** BEAM mean activity, and **G.** Fixed Ratio 1 % grazing pellets. **H-O.** Points and lines are unadjusted, but r and P come from the covariate-adjusted model. Green indicates *Myt1l*-Het and blue indicates WT, with females denoted as circles and triangles for males. **H-M.** Gene x subclass and behavior correlations, colored by genotype for: **H.** *Drd1* in dentate gyrus (DG) Glut neurons plotted by PR demand alpha, **I.** *Foxo1* in STR D1 neurons plotted by Bandit 100-0 Peak Accuracy, **J.** *Foxo1* in STR D2 neurons plotted by Bandit 100-0 Peak Accuracy, **K.** *Gpc3* in DG neurons plotted by PR demand alpha, **L.** *Reln* in STR D1 Gaba neurons plotted by Bandit 100-0 Peak Accuracy, and **M.** *Reln* in STR D1 Gaba neurons plotted by FR1 % grazing pellets. **N-O.** Cell Proportions correlated with Bandit 100-0 Peak Accuracy. **N.** CM-IAD-CL-PCN Sema5b Glut neuron cell proportions and **O.** Layer 4 RSP-ACA Glut neuron cell proportions.

Next, we examined the DEGs within the most dysregulated cell type, CA1-ProS neurons. This included seven genes (*Lypd1, Ptpru, Hunk, Tgfb2, Calb1, Satb2,* and *Fbn2*) which were also differentially expressed on Xenium as well (**Fig. 5D**). To visualize how the dysregulated genes mapped spatially to the cellular populations, we scored Xenium CA1-ProS neurons on the CA1-ProS HET-vs-WT signature defined by snRNA-seq (score = mean expression of upregulated minus downregulated genes). As expected, HET mice showed higher mean signature scores than WT (difference +0.053 ± 0.005, p =3.9e-09; n = 12 WT, 12 HET mice; linear model with cohort and sex as covariates; **Fig. 5F**). Further we observed the dysregulation was evenly dispersed across the CA1 region, without any evident subregional bias (**Fig. 5G).**

Previously we observed MYT1L was enriched in its regulation of other transcriptional regulators^22^. So, we asked how many DEGs in our data were known transcription factors themselves, and found that 55 spatial subclass-gene pairs encompassed 27 unique TFs. Of these 27 TFs, 14 appear more than once (number of subclasses): *Cux2* (7)*, Dbp* (6)*, Sox5* (5)*, Bcl11b* (3)*, Bhlhe40* (3)*, Klf6* (3)*, Rorb* (2)*, Egr1* (2)*, Fosb* (2)*, Id2* (2)*, Bcl6* (2)*, Egr2* (2)*, Cebpb* (2). Finding *Bcl11b* as a repeated TF agrees with prior work from our group showing *Bcl11b* as differentially expressed, an increase in BCL11B-positive neuron density, and open chromatin in *Myt1l*-Hets^11,22^. We also tested whether any other transcription factors significantly change for genes shared by spatial and snRNA across all subclasses, and found that *Cux2*, important for brain development, is upregulated in both Xenium and FLEX in L2/3 and L4/5 IT CTX neurons (**Fig. S12**). Interestingly, *Cux2* is recognized as a strong candidate (2) and syndromic (S) by the Simons Foundation Autism Research Initiative, and mutations can cause developmental and epileptic encephalopathy^40^.

### Genotype-related variation in behavior is associated with cell-type-specific gene expression and cell proportions

Genotype substantially influences variation in several behavioral outcome measures. Our analysis aimed to find the cell types and gene programs most closely associated with these behavioral outcomes, and to determine whether some behaviors are more strongly linked to gene expression than others (**Fig. 6A**). We also tested whether cell-type composition explains variation in behavior beyond expression alone (**Fig. 6B**). To ask whether individual differences in behavior were reflected in the transcriptome, we related the behavioral measures in **Fig. 1 and 2** (PR demand alpha, Bandit 100-0 peak accuracy, Bandit 80-20 peak accuracy, BEAM mean activity, and FR1 % grazing pellets) to snRNA-seq pseudobulk expression in the 20 mice profiled by both assays (10 WT, 10 *Myt1l-*Het; 5F/5M per genotype). For 12 mice (6 WT, 6 *Myt1l-*Het; 3F/3M per genotype), we have both spatial and behavior, which we used as our cross-assay validation. For each subclass, we modeled expression as a function of each behavior, together with sex and processing batch as covariates, completely naive to genotype (**Fig. 6A**), and focus on those associations that replicate across platforms.

In sum, we identify 68 subclass-gene-behavior relationships (**Supplementary File 4**, replication_genes.csv) which replicated in both snRNA-seq and Xenium out of 210 testable pairs across assays (**Fig. 6C-G**). These relationships were notably more abundant in 4 out of the 5 behavioral assays tested. Grazing had the strongest replicated relationship, followed by PR demand alpha, Bandit 80 and Bandit 100. We were encouraged that out of 210 testable gene-behavior pairs, the majority were in the same direction across platforms (171/210, 81%, **Fig. 6C-G**), showing considerable agreement. We also addressed whether our replicated results withstood against a permuted null distribution, and found that our observed replicated hit rate (n=65) was well above random chance (p = 0.002, n=500 permutations, **Fig. S13**)

Overall, across behaviors we found the most correlated and replicated cell subclasses for gene expression were broadly hippocampal (DG Glut, CA1-ProS Glut) and striatal (STR D1 Gaba and STR D2 Gaba) pointing us towards a striatal dopaminergic receptor neuron and hippocampal circuit hypothesis. Indeed, we also observed several dopamine-related genes, such as *Drd1* – dopamine receptor D1, in dentate gyrus neurons being anticorrelated with progressive ratio demand (**Fig. 6H**). Of the 68 replicated subclass-gene-behavior relationships, we observed 47 unique genes and 20 were associated in more than one subclass or behavior: we saw *Foxo1* appear thrice, and *Adamts3, Adamtsl1, Crtac1, Fosl2, Gadd45g, Gpr26, Gpr83, Hunk, Ier5, Lypd1, Onecut2, Oprk1, Otof, Reln, Rreb1, Rxrg, Sulf1, Syt6, Ust* twice each (**Supplementary File 4**, replication_genes.csv). We observed that *Foxo1* has a positive correlation with Bandit 100-0 accuracy in both STR D1 Gaba (**Fig. 6I**) and STR D2 Gaba (**Fig. 6J**) neurons, and an anticorrelation with FR grazing, potentially supporting **Fig. 2F**. Other genes, such as *Gpc3*, also had strong, replicated associations with PR demand (**Fig. 6K**). Finally the gene *Reln* in STR D1 Gaba neurons showed both a strong positive relationship with Bandit 100-0 accuracy (**Fig. 6L**) and a strong negative relationship with FR grazing (**Fig. 6M**), suggesting it could explain the correlations observed in **Fig. 2F**.

One note regarding the associations above is that a portion of the variation in behavior is related to genotype. Thus, an association of a transcript to behavior could reflect that both are independently changed by *Myt1l* mutation, rather than the transcriptional change causing the behavioral change. Therefore, to test whether any of our findings were associated with behavior regardless of genotype, we repeated the analysis including genotype in the model (also coincidently testing sensitivity with the now lower sample size within each genotype). Of the 68 associations, 49 were independent of genotype in snRNA-seq, and 3 in Xenium data (which has notably lower sample size, n=6 per genotype), with 2 shared (same direction, FDR < 0.10, **Fig. S14**). Notably, the two shared within-genotype associations relate *Foxo1* and *Rxrg* expression to Bandit 100-0 accuracy in both STR D1 medium spiny neurons (**Fig. 6I, J**). Most of the remaining associations kept their direction in Xenium (64 of 68 overall) but did not reach significance, which may reflect limited power with 12 mice. In sum, our identified subclass-gene-behavior relationships point to a shared axis that might influence our trait-like behavioral patterns - a subset of which are clearly associated even within WT mice.

Lastly, we found four cell types with significant association between Bandit 100-0 peak accuracy and cell proportion (**Fig. 6B**), suggesting the abundance of a cell type may also influence behavior. The cell type proportion results show the same direction of effect in Xenium for two cell populations of interest: thalamic CM-IAD-CL-PCN Sema5b Glut and L4 RSP-ACA Glut cells (**Fig. 6N-O**), but are not significant in the less-powered Xenium.

## DISCUSSION

This study expands our understanding of how *Myt1l* haploinsufficiency preferentially disrupts transcriptional programs in limbic and corticostriatal circuits that regulate learning, motivation, and feeding. We also addressed outstanding questions from prior work, determining that some, but not all transcriptional phenotypes persist into adulthood. We confirm previous findings that *Myt1l*-Het mice are hyperactive, and that deep cortical layers exhibit transcriptional changes that persist into adulthood. Our research further highlights the hippocampus as the most transcriptionally affected brain region in *Myt1l*-Het mice across data modalities, which is a brain region heavily involved with learning and memory. In spatial data, we also find there are altered neuronal cell proportions in the adult isocortex, amygdala, and thalamus.

Analysis using the WU-SMAC behavioral pipeline has extended prior knowledge on behavioral phenotypes. *Myt1l-*Het mice display alterations including home-cage hyperactivity, grazing, and a deficit in reversal learning. Notably, we defined a trait-like axis of behavioral outputs within mice that correlate across tasks, even those completed on different days. Specifically, a mouse that is more hyperactive is more likely to perform less accurately on the Bandit 100 task and also graze more. These correlations suggest that these behaviors may be interrelated at a circuit level. Indeed, some of our prior studies examining social motivation and the fear conditioning support hyperactivity potentially affecting performance on other tasks^11^. Furthermore, clinical studies suggest decreasing hyperactive behaviours specifically increases attention in children with ADHD and improves learning. This suggests that interventions that reduce hyperactivity could improve performance on decision making tasks and also restore normal meal patterning. A recent review highlighted many mouse mutants^41^ that, like MYT1L, induce hyperactivity, in addition to more traditional models based, for example, on selective breeding or dopamine dysfunction. Compared to these, MYT1L has the added benefit of linking to a patient syndrome that also frequently shows hyperactivity and even ADHD diagnoses.

Here, we also determined correlations between behaviors exhibited in the mice and gene expression and cell type proportion (**Figure 6**), expanding on our earlier work associating cellular/molecular features to individual behavior for social measures^24^, and testing the sensitivity of the approach using spatial transcriptomics - which proved to both increase cell numbers and decreased sample-to-sample variation in cell proportion relative to parallel single cell approaches. This analysis defined replicated associations to a range of cell types and individual genes within them (**Table 1**). These include a mix of associations likely specific to *Myt1l* mutation, as well as intriguing relationships that are robust even within genotype, highlighting particularly striatal, hippocampal, and thalamic cell types.

The striatum has an established role in value based decision making where striatal D1- and D2-expressing projection neurons contribute to different components of value based decision-making. Inactivating D1 receptor neurons impairs the animal’s ability to select the rewarded action, whereas impaired D2 signalling impairs the association of a reward with an action^42–45^. Thus, alterations in either D1 or D2 receptor signaling could be associated with decreased accuracy in our Bandit tasks. Moreover, the positive correlation of *Foxo1* and *Reln* with Bandit 100 accuracy in striatal D1 and/or D2 neurons (**Fig. 6**) could potentially indicate a disruption in the function of these neurons which may lead to the impairment in the value-based decision making of *Myt1l-*Het mice. Beyond value-based decision-making, striatal D2 receptor-expressing neurons also play an important role in locomotion, where reduced indirect pathway output promotes locomotion and increased inhibitory output suppresses movement^46–50^. Although we did not observe significant correlations between gene expression in STR D2 neurons and BEAM activity, the identification of STR D2 as a genotype DEG in Xenium data suggests altered STR D2 neuronal function may contribute to hyperactivity observed in *Myt1l*-Het mice. Due to the relationship we observed in the behavior between accuracy and BEAM activity, these neurons could be a target for further investigation and therapeutic manipulation.

A key question of our research was to understand how MYT1L acts across brain regions leveraging an approach that assesses them in parallel, and including limbic and subcortical brain regions that control many behavioral circuits. Notably, we recovered the largest numbers of DEGs within hippocampal subclasses. Previously, SNPs linked to decreased MYT1L expression in the hippocampus and cortex in the general population were associated with decreased hippocampal volume and altered activity during memory retrieval, suggesting that MYT1L may play a role in memory in humans^51^. Additionally, we found that thalamic CM-IAD-CL-PCN Sema5b is a top genotype-DE subclass in both snRNA and Xenium. This subclass shows genotype differences in expression and abundance, and a link to the reward-learning task. With the STR D1 GABAergic neuron changes we note, this highlights a thalamostriatal theme for *Myt1l* haploinsufficiency. This echoes work in human cell models, where patient-derived induced neurons and cortical interneurons showed alterations in synapse formation, electrophysiology, and gene expression^9,52^, supporting that both glutamatergic and GABAergic cells can be affected by *MYT1L* mutation. We also report increased glutamatergic cells in the medial amygdala, which could potentially drive emotional sensitivity and behavioral dysregulation frequently observed in MYT1L Syndrome. In addition, *Gpr83,* which we identified as significantly correlated with both PR demand alpha and Bandit 80-0 accuracy in DG neurons across datasets, codes for a G protein-coupled receptor and is a druggable target associated with anxiety-like behavior that could potentially be tested in future studies^53^.

One strength of this work was that data collection across animal cohorts was intermittent over time, and isolation methods and reagents between batches varied and thus, we identified the most robust transcriptomic changes that exceed technical variation. It also allowed us to explore sensitivity of parallel spatial and snRNAseq for detecting biological differences. Specifically, we sought to address whether having fewer genes on a panel can still be sensitive enough to allow detection of differentially expressed genes or significant changes in cell type abundance compared to more traditional scRNA-seq approaches, as each spatial transcriptomics panel captured only 480 of ∼18,000 protein-coding genes. Interestingly, we found that the depth and sensitivity for spatial data to detect DEGs was better than snRNA-seq (**Fig. 5**), though this may also be impacted by reduced multiple hypothesis testing burden. For example, we were able to recapitulate prior findings of *Bcl11b* upregulation^11,22^ in spatial data, but not snRNA-seq. In addition, defining which cell types are most transcriptionally dysregulated using DEGs in snRNAseq is imperfect due to ambient RNA, differences in cell population sizes between samples, inter-cell-type variability, differences in sequencing depth, and the exclusion of very small cell populations from the analysis. We also found the proportion of glia detected in the overall single-nucleus data was much lower than expected, most likely reflecting glial cell loss during dissociation and fixation, and suggesting that spatial transcriptomics may be more trustworthy for studying glial biology and cell type proportions (**Fig. S6 and S7**). However, due to the increased cost of spatial transcriptomics, we had fewer samples and were less well powered to detect subclass-gene-behavior relationships (**Fig. S14**). However, as per-animal costs drop and size of gene panels increase, spatial technologies may replace snRNA-seq.

Comparison of overall cellular and molecular findings only partially replicate the work at other ages. For example, we observe here L4/5 IT neurons being increased in *Myt1l-*Hets in adulthood but decreased at P21, though our sample sizes are much larger and we may be better-powered here, and the studies cover somewhat different regions of cortex. In addition, we previously reported an excess of DARPP-32+ striatal-like inhibitory neurons in the cortex of *Myt1l*-Het mice from E14 through P21, confirmed by immunofluorescence in deep cortical layers at P21^21^. However, here we found no evidence that cells annotated as striatal MSNs are overrepresented in the adult *Myt1l*-Het cortex. But, we did find an increase of the MSN marker *Ppp1r1b (*DARPP-32) in deep layer neurons. Thus, the excess of DARPP-32-expressing cells in deep cortical layers persists into adulthood, but in the adult data presented these cells are annotated as cortical neurons. This could reflect either differences in annotation algorithms available at the time, differences in sequencing platforms, or some biological mis-specification of cellular identities during development in *Myt1l* mutants that resolves by adulthood - indeed we previously reported such perturbations specifically of cellular identity genes in hypothalamus for MYT1L^24^ and thus it may be a common feature across NPD models^27^. Regardless, a future meta-analysis of all existing single cell data through a singular pipeline across ages may help resolve these issues, although differences across platforms could present challenges.

In sum, the work presented here contributes to our understanding of MYT1L Syndrome, and highlights cellular and molecular features in limbic circuits that may be central to some of the most challenging features in hyperactivity and learning in the patients. We also demonstrate sensitivity of the various molecular platforms to biological changes, and association with behavior. We note sample sizes here were sufficient for robust effects, yet such associations will likely substantially benefit from the much larger amounts of data, and better inference of causality, that will become possible as this same combined pipeline is implemented across dozens of additional NPD-associated gene mutations.

## METHODS

### Animals

All experimental protocols were approved by and performed in accordance with the relevant guidelines and regulations of the Institutional Animal Care and Use Committee of Washington University in St. Louis and were in compliance with the US National Research Council’s Guide for the Care and Use of Laboratory Animals, the US Public Health Service’s Policy on Humane Care and Use of Laboratory Animals, and the Guide for the Care and Use of Laboratory Animals.

All mice used in this study were maintained and bred in the vivarium at Washington University in St. Louis. For all experiments, adequate measures were taken to minimize any pain or discomfort. The colony room lighting was on a 12h:12h light/dark cycle (lights on 6 a.m. to 6 p.m.); room temperature (∼20-22°C) and relative humidity (50%) were controlled automatically. Standard lab diet and water were freely available outside of operant testing described below. Mice were housed in individually ventilated translucent plastic cages (28.5 x 17.5 x 12 cm) with corncob bedding and nestlet squares. Breeding cages also received a cardboard tube (Bio-Tunnels, Bio-Serv). Upon weaning at postnatal day (P) 21, mice were group-housed according to sex and genotype. Generation of the *Myt1l* haploinsufficiency model was described previously^54^. Breeding pairs for experimental cohorts comprised *Myt1l* heterozygous mutants (Hets, JAX Stock No. 036428) and wild-type (WT) C57BL/6J mice (JAX Stock No. 000664) to generate male and female *Myt1l-*Het and WT littermates. C57BL/6J WT mice served as sex-matched social partners for the social interaction assay and were derived from C57BL/6J breeding.

### Behavioral testing

The behavioral pipeline for the WU-SMAC animals is schematized in **Fig. 1A**. Starting at P81, all animals were single-housed, and a Feeding Experimentation Device 3 (FED3) device was placed in the cage with no other food source and standard ad libitum access to water via an automatic watering device. Four FED3 tasks were conducted. The animals were first tested in the Bandit 100:0 task for 3 days, followed by one day of a fixed ratio 1 (FR1) task. At the end of the FR1 task, the FED3 device was removed from the cage, normal chow was returned, and diurnal activity levels were monitored using a Body Event Analysis Module (BEAM) device in the cage for 72 hours. At the completion of BEAM monitoring, the BEAM device and standard chow were again removed from the cage, and the FED3 device was replaced. The mice were then tested in the Bandit 80:20 task for two days and then a progressive ratio one (PR1) test for another two days. At completion of the PR test, the FED3 device was removed from the cage, and standard chow was returned. Four days later, the animals were assessed for individual and social behaviors, immediately followed by euthanasia and brain extraction within 45 minutes for downstream processing for spatial transcriptomics and snRNASeq. All husbandry tasks and behavioral testing were conducted by female experimenters blinded to genotype.

### FED3 operant testing

Behavioral testing was conducted using the FED3, a battery-powered, programmable pellet dispenser (Matikainen-Ankney et al. 2021). FED3 devices were placed in the home cage, allowing mice to interact with the plastic-covered (such that the mice cannot climb above or around) device around the clock under closed-economy conditions, meaning that all food pellets were earned from the FED3 device. Across all tasks, FED3 logged the timing of nose-pokes, pellet deliveries, and pellet retrievals for offline analysis. Each mouse completed four tasks on FED3 in this study. All tasks are based on published protocols^28,55^. Mice were returned to *ad libitum* chow with the FED3 removed from their cage during the weekend between the two testing weeks.

#### Exclusion criteria for behavior testing

Mice were excluded based on predefined criteria to ensure data quality and animal welfare. Sessions were also excluded in cases of technical issues, including device malfunctions, pellet dispenser jams, or data logging failures.

#### Bandit 100:0

In the 100:0 Bandit task, poking on one nose-poke resulted in pellet delivery with 100% probability, whereas poking the other resulted in a 10-second timeout with a white noise stimulus delivered the entire time. These contingencies switched every 20 pellets, such that the previously rewarded port now delivered the 10-second timeout, and the previously unrewarded port delivered a pellet. As in all FED3 tasks, a new pellet could not be earned until the previously delivered pellet was removed from the well. All mice completed this task for 3 days straight, resulting in ∼300-400 pellets earned and ∼15-20 contingency switches for mouse.

#### Fixed-ratio 1 (FR1)

In FR1, the left nose-poke delivered a pellet, while the other poke had no programmed consequence. After pellet delivery, the mouse was required to retrieve the pellet from the food well before another pellet could be earned, preventing pellet accumulation in the hopper. There was no additional timeout after pellet retrieval, so mice could earn pellets as quickly as they retrieved them.

#### Bandit 80:20

This variant of the Bandit task reduced the probability of reward from 100% to 80% on the high-value port and increased the probability of reward from 0% to 20% on the low-value port. All trials where a pellet was not delivered resulted in a 10s timeout with white noise stimulus, regardless of whether they occurred on the high or low-value port. Mice completed this task for 2 days straight.

#### Progressive-ratio 1 (PR1)

In PR1, mice started by earning a pellet with one poke on the Left side, and for each successive pellet, the response requirement increased by one nose-poke. Thus, the second pellet required two pokes, the third required three pokes, etc. Because the task was run continuously in the home cage under closed-economy conditions, a reset rule was used to allow animals to reset the ratio after pauses in responding: if the mouse made no nose-poke on the left for 30 minutes (defined as a “break-point”), the response requirement reset back to 1. In this way, animals completed multiple “runs” across the task, allowing us to obtain repeated measurements of breakpoints and other metrics.

#### Demand curve modeling for the PR1 task

PR1 data were modeled as a behavioral economic demand curve by quantifying the number of pellets earned as a function of fixed-ratio requirement (i.e., price) ^56^. Demand curves were fit separately for each mouse and normalized to maximal consumption at Q0, the theoretical consumption at zero cost. The parameter α, representing the food price at which consumption declined to 50% of its maximal value, provides an index of demand elasticity. We also report the slope at α, which reflects how sharply consumption falls around this transition point and thus provides an index of cost sensitivity across the dynamic range of the curve.

#### Diets

Grain pellets (20mg grain-based pellets, 10% fat, 25% protein, 64% carbohydrates, 3.35kcal/gm metabolizable energy, Bio-Serv F0163) were provided via the FED3 device on testing days, and standard laboratory chow (5053 - PicoLab® Rodent Diet 20, 13% fat, 24% protein, 62% carbohydrates, 3.02kcal/gm metabolizable energy) was provided *ad libitum* when FED3 was not in the cage. Water was always available *ad libitum*.

### Diurnal activity monitoring

Diurnal activity levels were assessed over 72 hours using an in-cage Body Event Analysis Module (BEAM) device (BEAM version 1, Library version 2.0.7). The BEAM is an in home-cage passive infrared (PIR) sensor that senses movement of heat. The threshold of movement is >2 cm/s so this is limited to locomotion and excludes tracking of small head movements and grooming. More information on analysis and the device, respectively, is available directly in “Statistical Analysis of Behavioral Data” (below).

### Statistical Analysis of Behavioral Data

For the FED3 and BEAM data, CSV files generated were processed with custom Python scripts (Python version 3.6.7). One- or two-way analysis of variance (ANOVAs) with post-hoc t-tests or paired or unpaired t-tests were used to compare groups as appropriate, using Bonferroni corrections to control the family-wise error rate. ANCOVA was used for covariate analysis to assess the contribution of weight. P-values < 0.05 were considered significant. Data sets are presented as mean ± SEM. The number of animals per experiment is listed as n=number of animals. ChatGPT and Google Gemini were used for assistance with coding, but the Authors take full responsibility for all analysis code. All data, analysis, and visualization code are available at https://github.com/KravitzLab/Murrell2026.

Behavioral statistical analyses for Individual Behavior, Social Interaction, and weight data visualization for data were conducted using IBM SPSS Statistics (v.31). Prior to analyses, data were screened for missing values and fit of distributions with assumptions underlying univariate analysis, including the Shapiro-Wilk test on z-score-transformed data and qqplot investigations for normality, Levene’s test for homogeneity of variance, and boxplot and z-score (±3.29) investigation for identification of influential outliers. ANOVA was used to analyze data where appropriate, and simple main effects were used to dissect significant interactions. Sex was included as a biological variable in all analyses. Multiple pairwise comparisons were subjected to Bonferroni correction, where appropriate. For data that did not fit univariate assumptions, non-parametric tests were used or confirmed parametric results.

The critical alpha value for all behavioral analyses was p < .05 unless otherwise stated. The behavior datasets generated and analyzed during the current study are available from the corresponding author upon reasonable request.

### Individual Behaviors and Dyadic Social Interactions

On P84, behavioral patterns of individual mice as well as behaviors in dyadic, full contact social interactions were assessed using the Individual Behavior and Social Interaction paradigm. The apparatus measured 15 x 38 x 48 cm, with the bottom 12 cm of the apparatus constructed from opaque white acrylic and the remainder translucent clear acrylic, and filled with clean, corn cob bedding. Overhead white lighting illuminated the cage at 700 lux within the cage. The paradigm consisted of three consecutive 10-minute trials. In the first trial, the age- and sex-matched C57BL/6J stimulus mouse was allowed to freely explore the chamber to acclimate to the environment. During the second trial, the stimulus mouse was moved to a clean holding cage, and the test animal was allowed to freely explore the test chamber for 10 minutes to acclimate to the environment. This trial was video recorded using a GoPro Hero12 Black camera to assess individual behavior patterns. Finally, the stimulus animal was added back into the test chamber, and the social interaction between the two mice was recorded for the third trial. The chamber was cleaned with 0.02% chlorhexidine solution between test animals.

Pose estimation software (DeepLabCut, version 3.0.2) was used to track body parts in space and time from the videos^57,58^, building upon a previously built model^59^. Specifically for Individual Behavior videos, we labeled 80 frames taken from 4 videos (totaling 900 frames in the model), and 90% were used for training. We used a dlcresnet_50-based neural network with default parameters for 190 training epochs. We validated with nine shuffles and found the test error was 5.52 pixels, with the training error at 2.28 pixels (image size was 1920 by 1080). We then used a p-cutoff of 0.6 to condition the X, Y coordinates for future analysis. This network was then used to analyze all videos in the experiment.

For Individual Behavior, the random forest classifier Simple Behavior Analysis (SimBA)^60^ was then used to extract behavior patterns from the pose estimation data, building upon a previously built model^59^. Training videos were annotated for jumping and grooming behavior using the SimBA event-logger, with 37 annotated behavior files. Random forest classifiers were trained using default hyperparameters, and classifier performances were evaluated. We set the discrimination threshold for grooming to 0.48 and a minimum bout length of 1500 ms, and for jumping to 0.35 and a minimum bout length of 200 ms. Once classifiers were validated, predictive classifiers were applied to all videos in the dataset. Statistics regarding outcome variables of total time, the number of frames, total number of instances, mean instance interval, and mean interval between behavior instances were generated.

Specifically for Social Interaction videos, we labeled 50 frames taken from 4 videos (totaling 5,588 frames in the model), and 95% were used for training. We used a dlcresnet_101-based neural network with default parameters for 250 training epochs. We validated with twenty shuffles and found the test error was 13.77 pixels, with the training error at 12.98 pixels (image size was 1920 by 1080). We then used a p-cutoff of 0.6 to condition the X, Y coordinates for future analysis. This network was then used to analyze all videos in the experiment. We then employed a custom Python script^12^ that leveraged X, Y coordinates derived from DeepLabCut pose estimation for both the nose and tail base of mice to extract sniffing behaviors exhibited by the animals during Social Interaction. A sniff event was operationally defined as the nose point of one mouse being within a spatial proximity of 2 cm to the nose or tail base points of another mouse. Distinct categories of sniffing behaviors were identified based on the spatial relationships between the nose and tailbase points of interacting animals. Specifically, the interaction labeled as “Experimental Nose to Stimulus Nose” was indicative of facial, nose-to-nose sniffing. Moreover, the interaction denoted as “Experimental Nose to Stimulus Tailbase” represented instances where the experimental mouse initiated anogenital sniffing. Conversely, “Stimulus Nose to Experimental Tailbase” characterized situations where the stimulus mouse initiated anogenital sniffing. “Experimental Nose to Stimulus Tailbase” simultaneous with “Stimulus Nose to Experimental Tailbase” characterized situations where the anogenital sniffing was occurring simultaneously with both mice, termed a mutual circle^61^.

### Sample Collection and Brain Dissection

Mice aged P60-74 (Pilot) or P96-98 (WU-SMAC Production) were anesthetized with isoflurane and decapitated. The brain was rapidly removed from the cranium and transferred into a Peel-A-Way embedding mold (E6032-1CS) filled with chilled O.C.T. compound. The mold was then submerged in an isopentane bath pre-chilled with liquid nitrogen to flash-freeze the tissue. Following freezing, the O.C.T. block containing the brain was stored at −80 °C until cryosectioning.

### Tissue preparation for Xenium imaging

The O.C.T.-embedded brain was mounted onto the specimen holder of a Leica CM1860 cryostat, and initial sections were collected to verify under a light microscope that the cutting angle would yield coronal sections aligned with the Allen Brain Atlas. Once the tissue approached approximately −1.3 mm bregma, the O.C.T. block was scored with a blade along the midline to ensure that subsequent sections contained a full left hemisphere. Ten-micron hemisections were collected between −1.5 mm and −1.7 mm bregma, and one hemisection from each brain was placed onto a Xenium slide, generating 4–6 slides per brain. Xenium slides were kept in the cryostat at −18 to −20 °C during sectioning. After sectioning, the O.C.T. block was removed from the specimen holder, returned to its mold, supplemented with additional O.C.T. for cryoprotection, and stored at −80 °C. The next brain was then mounted, and steps were repeated, ensuring that each hemisection was placed on the Xenium slides without overlap and fully within the imaging area. This process continued until 5-6 hemisections from both sexes and genotypes were mounted on each Xenium slide, using 4-6 slides per brain. If sectioning of all brains could not be completed in a single day, Xenium slides were stored overnight at −80 °C before continuing. Completed slides were stored in Xenium slide holders at −80 °C until imaging, which was performed within four weeks of cryosectioning. Slides were transported on dry ice to Washington University’s Genome Technology Access Center (GTAC) for imaging.

### Nuclei Isolation

These data were collected during our nuclei isolation optimization experiments. Nuclei were isolated from frozen mouse brain tissue across four separate cohorts, with variations on our original published protocol available at dx.doi.org/10.17504/protocols.io.dm6gp9qjdvzp/v2. The first cohort (cohort 1) was prepared off slides with glass dounce homogenization, as described in the protocol above. The second and third cohorts (cohorts 2 and 3) introduced spermine and spermidine, but with and without glass dounce homogenization, respectively. Finally, our fourth cohort and final nuclei isolation (cohort 4) used the current protocol available here: https://dx.doi.org/10.17504/protocols.io.2bvjroqwwlk5/v1

### 10X FLEX Library Preparation and Sequencing

The 10X Genomics GEM-X FLEX v1 and v2 libraries were pooled, cleaned, and quantified as described according to the manufacturer’s instructions. This library pool was sequenced on a shared 25B flow cell on a NovaSeq X Plus (Illumina) instrument to a target depth of 20,000 reads per nucleus. Base calls were converted to FASTQ format and demultiplexed by the Genome Technology Access Center at the McDonnell Genome Institute (GTAC@MGI).

### Xenium Gene Panel Design

Both Pilot and WU-SMAC production gene panels were designed to include NPD-risk genes relevant to the SSPsyGene project, as well as genes useful for brain region annotation and activity-regulated genes. These gene sets were used as a seed, and additional genes were iteratively selected from highly variable genes in the BICCN ABC single-cell RNA-seq atlas^32^, identifying the minimally correlated candidate gene with all seed genes across all cell type annotations. This selection process was iteratively repeated and updated with each new gene selection, until all potential gene slots are occupied. The Xenium Panel Designer (https://cloud.10xgenomics.com/xenium-panel-designer) was used to evaluate panel compatibility. Incompatible genes were masked from the design algorithm. Overly high predicted global expression levels can cause optical crowding. In such cases, widely expressed genes were masked. The gene panel design process was repeated using the masked genes until panels were deemed compatible by the Xenium Panel Designer and until the inferred performance was sufficient. Pilot and WU-SMAC production gene panels were designed with different activity-regulated genes and region annotation genes.

### Xenium Spatial Transcriptomic Analysis

Samples on Xenium slides were processed on a Xenium Analyzer instrument. The Xenium Onboarding Analysis (XOA, version 3.1.0.0-4.0.1.0) pipeline was used to segment cells via analysis of nuclear (DAPI), interior (18S rRNA), and cell boundary (TP1A1/CD45/E-Cadherin) stains, after which transcripts were assigned to cells. Cells with fewer than 100 decoded counts (true transcripts and negative probes) and cells with area less than 20 μm^2^ were filtered out with Scanpy^62^. Gene expression matrices and metadata from these cells were packaged as AnnData objects. For cell type annotation, we input the AnnData objects into the Allen Institute MapMyCells^31^ web tool, mapping each sample individually to the Yao et al., 2023^32^ Allen Brain Cell (ABC) Atlas using hierarchical clustering. Manual region annotation was performed in the 10X visualization tool Xenium Explorer using a combination of cell segmentation stains and the density of transcripts known to be expressed in specific regions of the brain. Region annotations for each sample were exported as csv files or GeoJSONs and integrated into each sample’s AnnData object via the shapely (v2.1.0) Python package.

We employed the tool scCODA^34^ in the Python library Pertpy^63^ (v1.0.3) to perform differential abundance analysis between *Myt1l* heterozygous mutant and wild-type Xenium samples. Cells of each subclass in a region were counted and input into scCODA to determine if different genotypes featured significantly different numbers of each subclass. Sex and slide ID were included as covariates in the model formula. 0.01 was used as the scCODA false discovery rate. Only subclasses with a mean cell count greater than 25 in wild-type samples were reported in associated figures. Subclasses deemed as highly variable in comparisons of wild-type samples in unpublished Xenium data were excluded from representation in figures as well. Samples that were greatly damaged in a region were excluded from that region’s scCODA run.

### snRNA-seq Processing and Filtering

For alignment and quantification, we ran the 10X Genomics Cell Ranger pipeline (v.10.0.0) and aligned to the mm39 cellranger genome reference. For ambient removal, we used SoupX with soupQuantile at 0.9 and tfidfMin or 0.8. For quality filtering, we used scanpy^62^ with the following criteria: genes expressed in a minimum fraction of cells of 0.001, minimum genes = 500, and dynamic mitochondrial content cutoff per unsupervised cluster, removing cells above a threshold equal to the mean mitochondrial percent plus 2 * standard deviation (with a hard maximum of 25% mitochondrial reads). For doublet detection, we used scrublet^64^-based doublet scoring but did not apply scrublet-derived automated thresholds; instead, we used a combination of unsupervised cell-type mapping and UMI outliers to help annotate droplets that may contain doublets. We developed a multi-criteria (2-of-3) doublet removal using Scrublet scores (must be above the 85th percentile), over 60% KNN-assigned cell-label neighbor disagreement, and UMI outliers identified as the median + IQR. For cell type annotation, we used the Allen Institute MapMyCells^31^ tool with programmatic access, mapping each sample individually to the Yao et al., 2023^32^ Allen Brain Cell (ABC) Atlas using hierarchical clustering. Finally, we combined all annotated samples with gene alignment, normalized (10,000 and log1p), ran PCA (n = 90), UMAP (n neighbors = 25), and BBKNN^33^ batch correction per nuclei isolation group (cohort). We performed final clustering after doublet removal with the Leiden algorithm (resolution = 1.0, n_neighbors = 15).

### snRNA-seq Pseudobulk, Differential Expression

For single-cell pseudobulk, we aggregated cell counts by Allen Brian Cell Atlas subclass per sample, with a minimum number of cells to include as 20 cells per subclass/sample aggregation. We used the EdgeR^65^ generalized linear modeling framework to find differences in expression by genotype with both sex, quality, and batch/cohort as covariates.

#### Sample-quality covariate

For each mouse, we computed five scores:

- marker expression (log2 of 1 + summed CPM) for oligodendrocytes (*Plp1*, *Mbp*, *Mobp*, *Mag*, *Mog*, *St18*, *Ugt8a*, *Cldn11*, *Ermn*, *Trf*), astrocytes (*Gja1*, *Aqp4*, *Slc1a2*, *Slc1a3*, *Gfap*, *Aldh1l1*, *Sparcl1*, *Clu*) and microglia (*Cx3cr1*, *P2ry12*, *Hexb*, *Csf1r*, *C1qa*, *C1qb*, *Tmem119*), each in pooled neuronal pseudobulks
- neuronal marker expression (*Snap25*, *Syt1*, *Rbfox3*, *Stmn2*, *Gap43*, *Nrgn*) in pooled non-neuronal pseudobulks
- mitochondrial read fraction

The covariate was the first principal component of these z-scored scores.

We also required a minimum of 6 samples per genotype to include a cell subclass. In addition, we added a filter that requires a gene to be detected in >=10% of that cell type’s cells in >=50% of pseudosamples, to focus on robustly expressed genes. Finally, we counted a gene as differentially expressed if it met an FDR cutoff of 0.1; we did not apply a logFC filter to keep the false discovery rate equal between cell types of varying sizes. For spatial transcriptomic differential expression, we ran differential expression 3 ways: first, we split the n=24 data into the respective two cohorts, as the genes in the panel differed by over 50%, and also ran it on a combined dataset that only included 198 genes shared between panels. In our results, we report these combined DEGs. Spatial DE was run on all major brain regions, but heavily damaged or partially missing ventral regions (sAMY and HY) were excluded from reported results as they were deemed “not assessable” (**Supplementary Fig. 10**), though the authors will note they did not exhibit high numbers of DEGs across comparisons.

### Behavior–Transcriptome Association

We analyzed snRNA-seq pseudobulk counts (raw counts summed per mouse and subclass) for the 20 mice with behavioral data, using limma^66^ [3.68] and edgeR^67^ [4.10] in R [4.5.3]. The five behavioral measures were Bandit 100-0 and Bandit 80-20 peak accuracy, PR demand α, FR1 % grazing pellets, and BEAM mean activity. Pseudosamples with at least 20 nuclei were retained. A subclass was tested when at least 12 mice remained. Genes were kept if they passed filterByExpr. After TMM normalization and voom, we fit expression ∼ batch + sex + behavior with lmFit and eBayes, and tested the behavior coefficient. FDR was controlled by Benjamini–Hochberg within each subclass and behavior and considered significant at less than 0.1. Genotype was only added as a post-hoc analysis.

*Subclass proportions.* For each mouse, the proportion of nuclei in each subclass was computed with a pseudocount of 0.5 and logit-transformed. Subclasses with a mean of at least 20 nuclei per mouse that were present in at least 80% of mice were tested with limma (lmFit, eBayes) using the same design as for expression, with FDR controlled across tested subclasses for each behavior.

## Code Availability

Anthropic Claude, ChatGPT, and Google Gemini were used for assistance with coding, but the Authors take full responsibility for all analysis code. All single-cell, spatial, and integrated transcriptomic analysis code is available on GitHub at https://github.com/Dougherty-Lab/myt1l-limbic-striatal-transcriptomics. All FED3 and BEAM behavioral data and code to generate figures are available at: https://github.com/KravitzLab/MYT1L.

## Data Availability

Data will be available through the Neuroscience Multi-omic Archive (NeMO Archive), uploaded by the SSPsyGene data management team, DRACC, information will be available at https://sspsygene.ucsc.edu/

## ACKNOWLEDGEMENTS

This work was supported by the RM1MH138313 (JDD, SEM, AVK, RDM, HWG, RF, HVO), NIH P50 HD103525 (WashU IDDRC) and SFARI 734069 (JDD), and the Taylor Family Institute for Innovative Psychiatric Research, Washington University School of Medicine. We thank the Animal Behavior Subunit of the IDDRC at WashU for access to procedural space, and the Department of Neuroscience NeuroTech Hub for technical assistance. We would also like to thank the Genome Technology Access Center (GTAC) at the McDonnell Genome Institute (MGI; P30 CA91842), and other members of the SSPsyGene Consortium for their discussions and contributions to this work.

## Supplementary Information

**Supplementary Figure 1.**
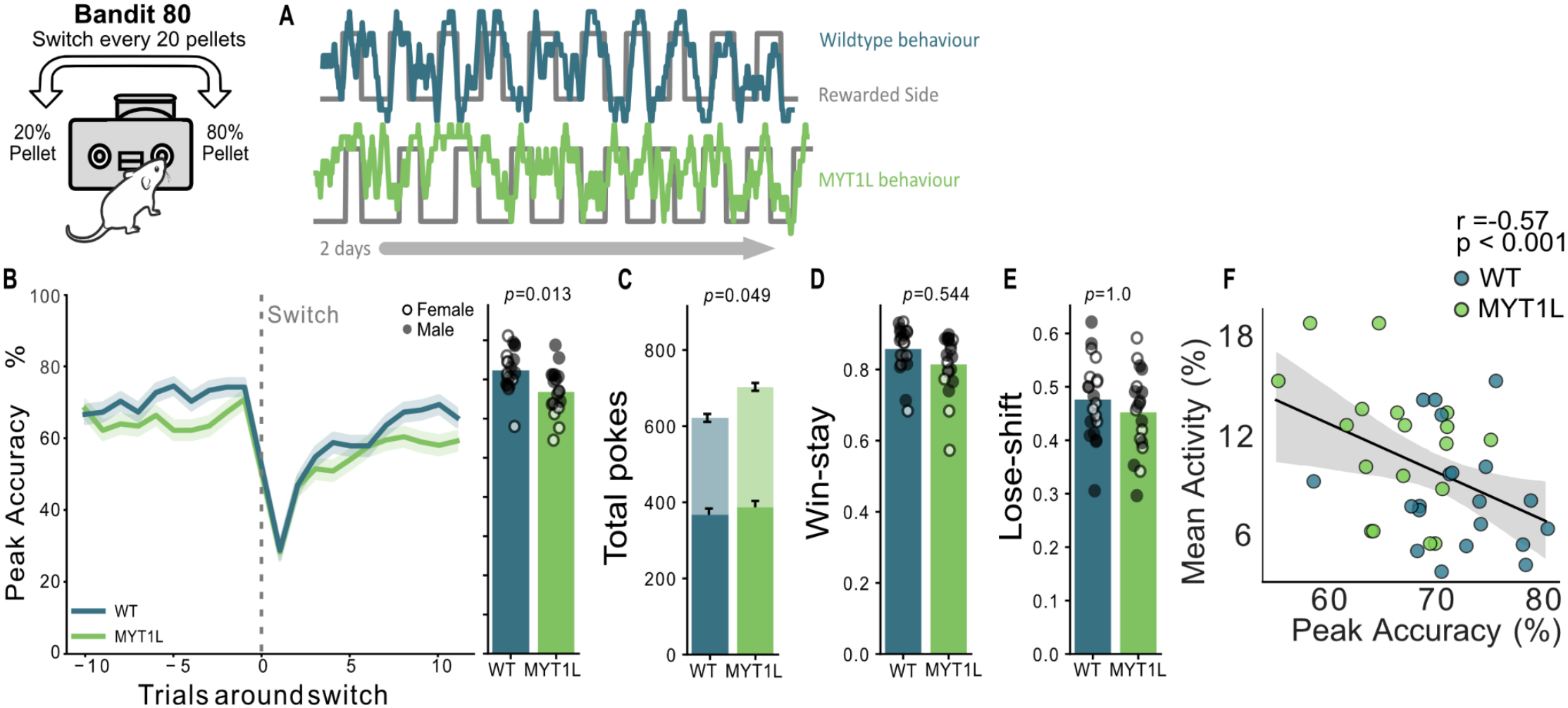
Performance in the Bandit 80:20 task mirrors that of Bandit 100. A. Schematic of the Bandit 80:20 task and example behavior from a WT mouse (teal) and a *Myt1l* haploinsufficient mouse (green). B. Accuracy (%) across the 10 trials before and after a switch split by genotype. Quantified peak accuracy (%) during the Bandit 100-0 task, effect of genotype F (1.35) = 10.97, p = 0.013, effect of sex F(1,35) = 7.68, p = 0.053. C, D, E. Total pokes effect of genotype F(1, 35) = 7.83, p = 0.049 Post hoc active pokes (Wt vs Het): t(35) = 0.77, p = 0.89, inactive pokes (Wt vs Het): t(35) = 3.92, p < 0.001. Win-stay effect of genotype F (1.35) = 3.03, p = 0.544, and lose-shift effect of genotype F (1.35) = 0.82, p = 1.0 in the Bandit 80-20 task. Female open circles, Males closed circles. F. Correlation of 48 hour locomotion activity and accuracy on the Bandit 80 task Pearson’s r = −0.57, p < 0.001. P values are Bonferroni corrected. No effect of sex unless mentioned.

**Supplementary Figure 2.**
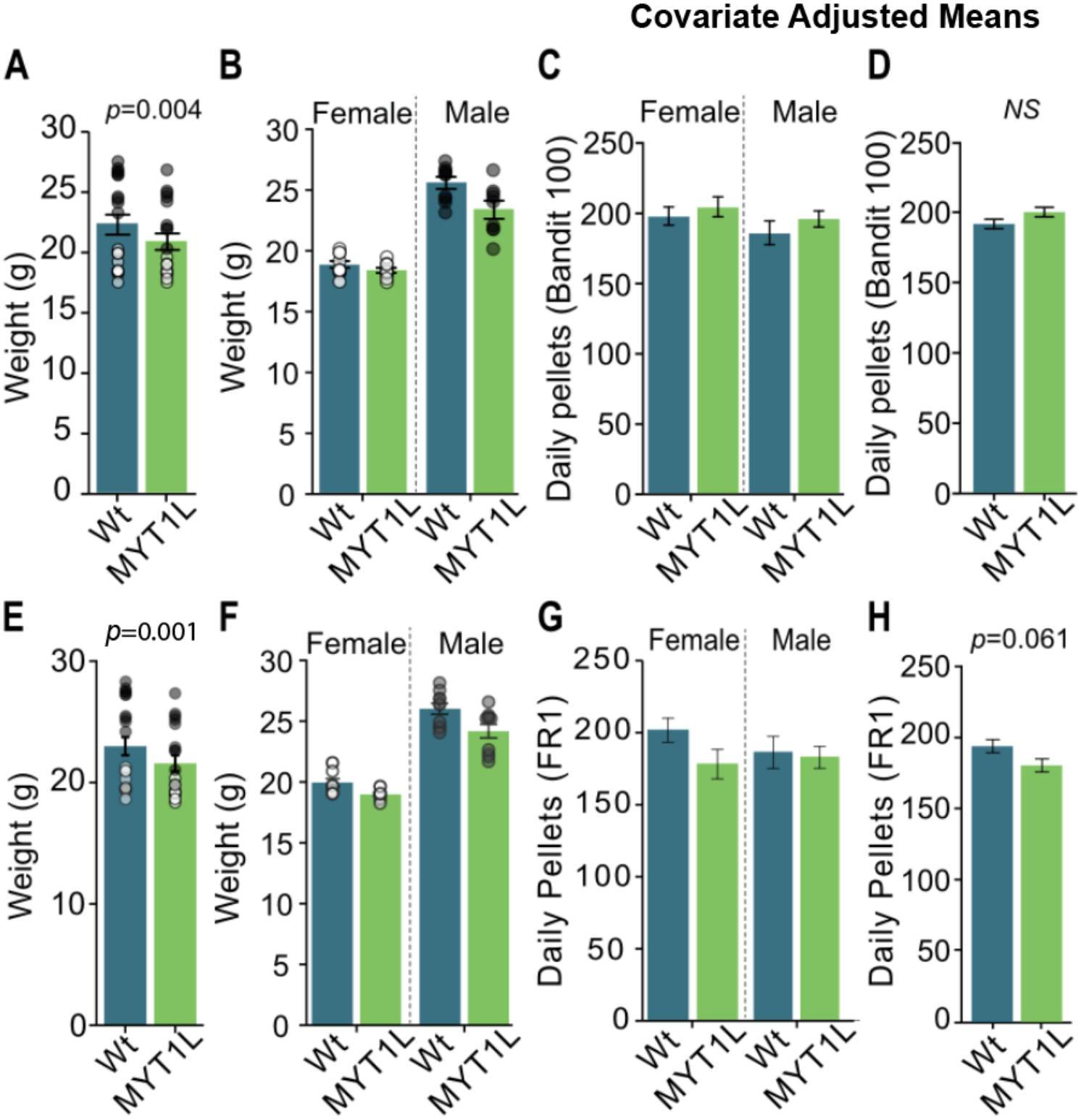
Influence of weight on daily pellet consumption across tasks. **A, B.** Weight at Bandit100 testing collapsed for sex (A) and split by females and males (B). Genotype, F(1,35) = 9.524, *p* = 0.004; Sex, F(1, 35) = 190.3, *p* = 1.0E-15; Genotype*Sex, F(1, 35) = 4.049, *p* = .052. **C, D.** Covariate adjusted means for daily pellets the Bandit100 task. Covariates in the models are evaluated at Weight = 21.59. Genotype, F(1,34) = 2.786, *p* = 0.104; Sex, F(1, 34) = .787, *p* = .381; Genotype*Sex, F(1, 34) = 2.488, *p* = .124, Weight, F(1, 35) = 2.488, *p* = .124. **E, F.** Weight at FR1 testing collapsed for sex (E) and split by females and males (F). Genotype, F(1,36) = 12.389, *p* = 0.0012; Sex, F(1, 26) = 198.2, *p* = 3.3E-16; Genotype*Sex, F(1, 36) = 1.170, *p* = .287. **G, H.** Covariate adjusted means for daily pellets in the FR1 task. Covariates in the models are evaluated at Weight = 22.284. Genotype, F(1, 35) = 3.750, *p* = .061; Sex, F(1, 35) = 0.120, *p* = .731; Genotype*Sex, F(1, 35) = 2.731, *p* = .107; Weight, F(1, 35) = 2.947, *p* = .095.

**Supplementary Figure 3.**
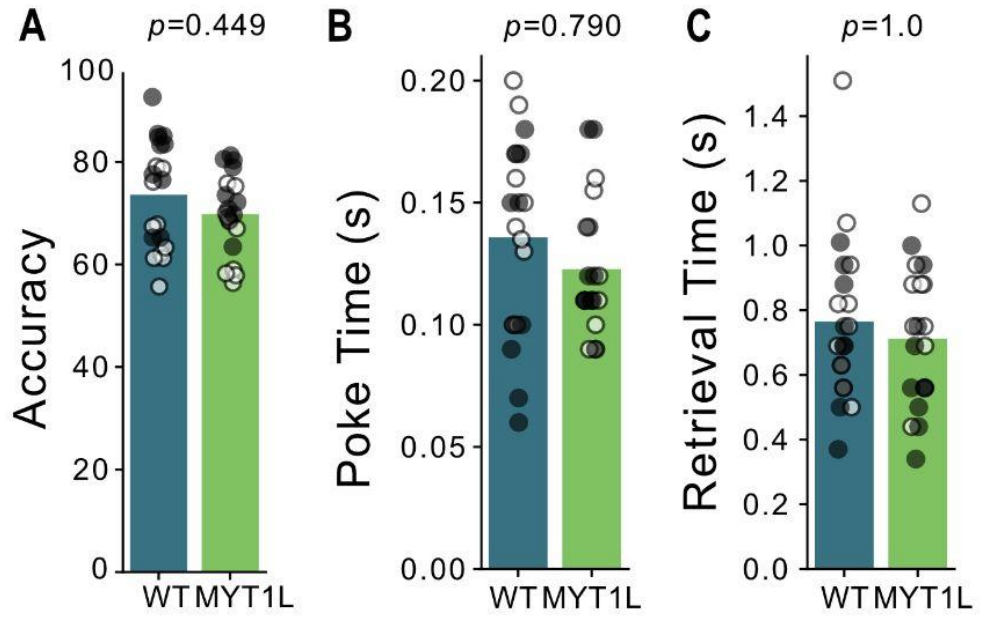
Motor related metrics are unchanged in FR1 task. **A.** Accuracy achieved during FR1 task (Genotype F(1, 36) = 2.17, p = 0.449; Sex F(1, 36) = 16.61, p < 0.001). B. Average time to poke in the active hole during FR1 task (Genotype F(1, 36) = 1.29, p = 0.79; Sex F(1, 36) = 0.43, p = 1). **C.** Time to retrieve the pellet during the FR1 task (Genotype F(1, 36) = 0.49, *p* = 1; Sex F(1, 36) = 3.42, p = 0.218). Females white points and Males black points.

**Supplementary Figure 4.**
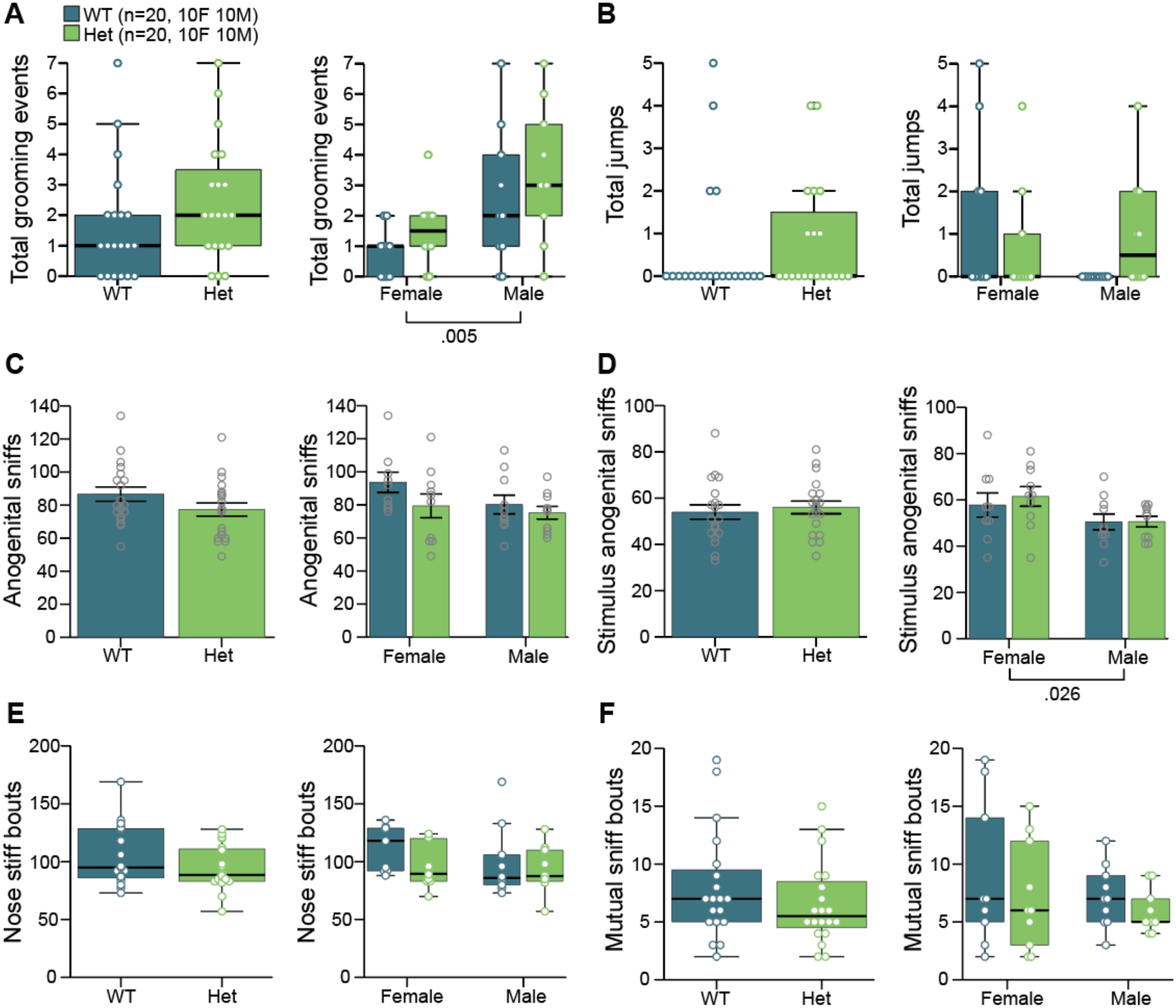
Comparable individual and social behaviors in Myt1l-Het and WT littermates. **A.** Total grooming events across 10 minutes (U = 143.5, z = −1.559, p = 0.121), segregated by sex (right panel). **B.** Total number of jumps during the 10 minute individual behavior assessment (U = 168, z = −1.070, p = 0.297), segregated by sex (right panel). **C.** Number of total anogenital sniffs initiated by the experimental mouse (*Myt1l*-Het or WT, F(1, 35) = 2.767, p = 0.105), segregated by sex (right panel). **D.** Number of total anogenital sniffs initiated by the stimulus mouse paired with either a *Myt1l*-Het or WT partner (F(1, 35) = 0.240, p = 0.628), segregated by sex (right panel). **E.** Total nose to nose sniffs by experimental (*Myt1l*-Het or WT, U = 146.5, z = −1.223, p = 0.227) and stimulus partner mice, segregated by sex (right panel). **F.** Total mutual sniff bouts, defined as nose to anogenital area for both experimental (*Myt1l*-Het or WT, U = 150.5, z = −1.118, p = 0.270) and stimulus partner mice, segregated by sex (right panel). For panels C and D, grouped data are presented as means ± SEM. For panels A, B, E and F, grouped data are presented as boxplots with thick horizontal lines respective group medians, boxes 25^th^ – 75^th^ percentiles, and whiskers 1.5 x IQR. Individual data points are circles.

**Supplementary Figure 5.**
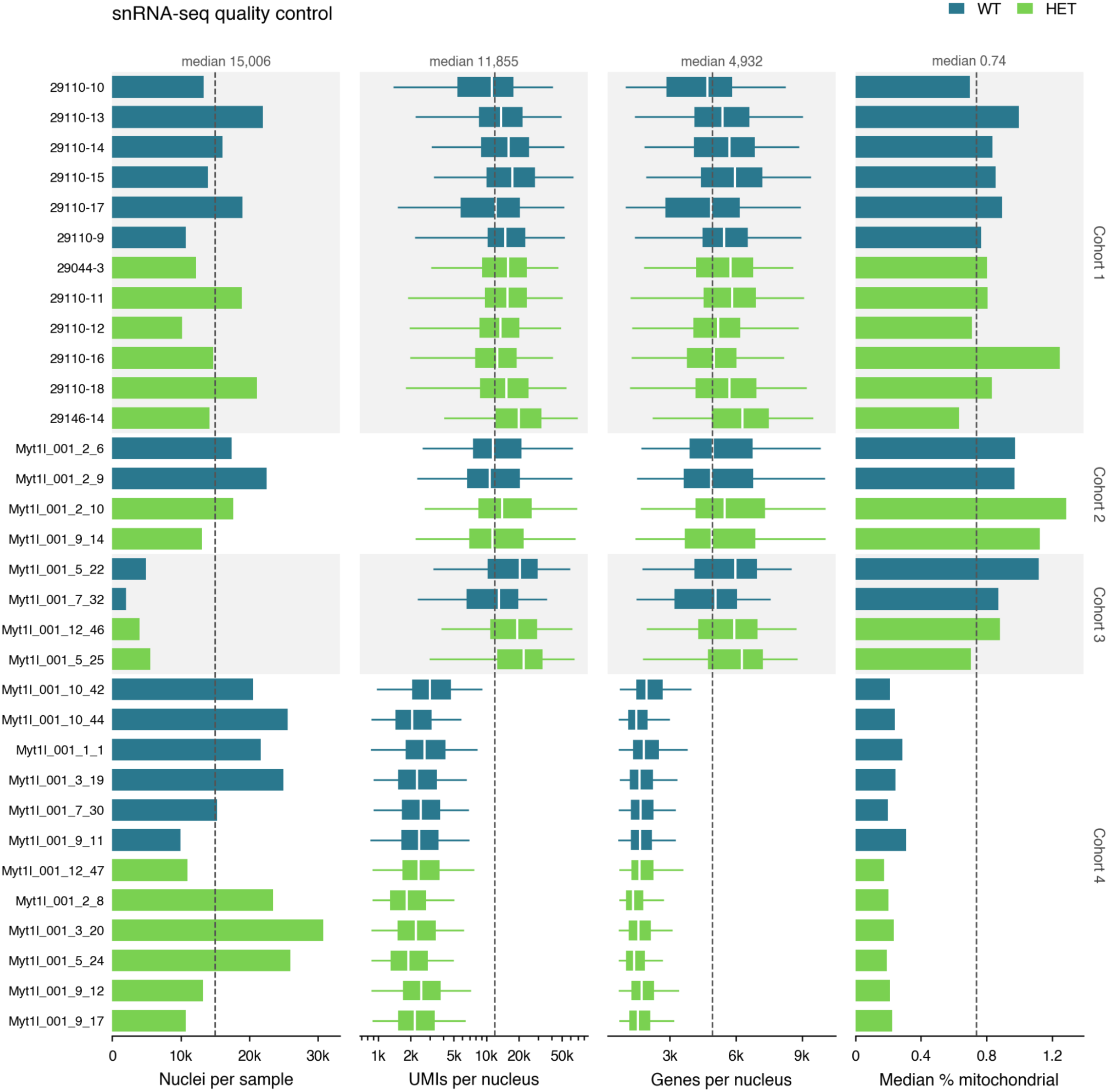
Quality control metrics for single cell data including cells per sample, UMIs per cell, genes per cell, and median mitochondrial content.

**Supplementary Figure 6.**
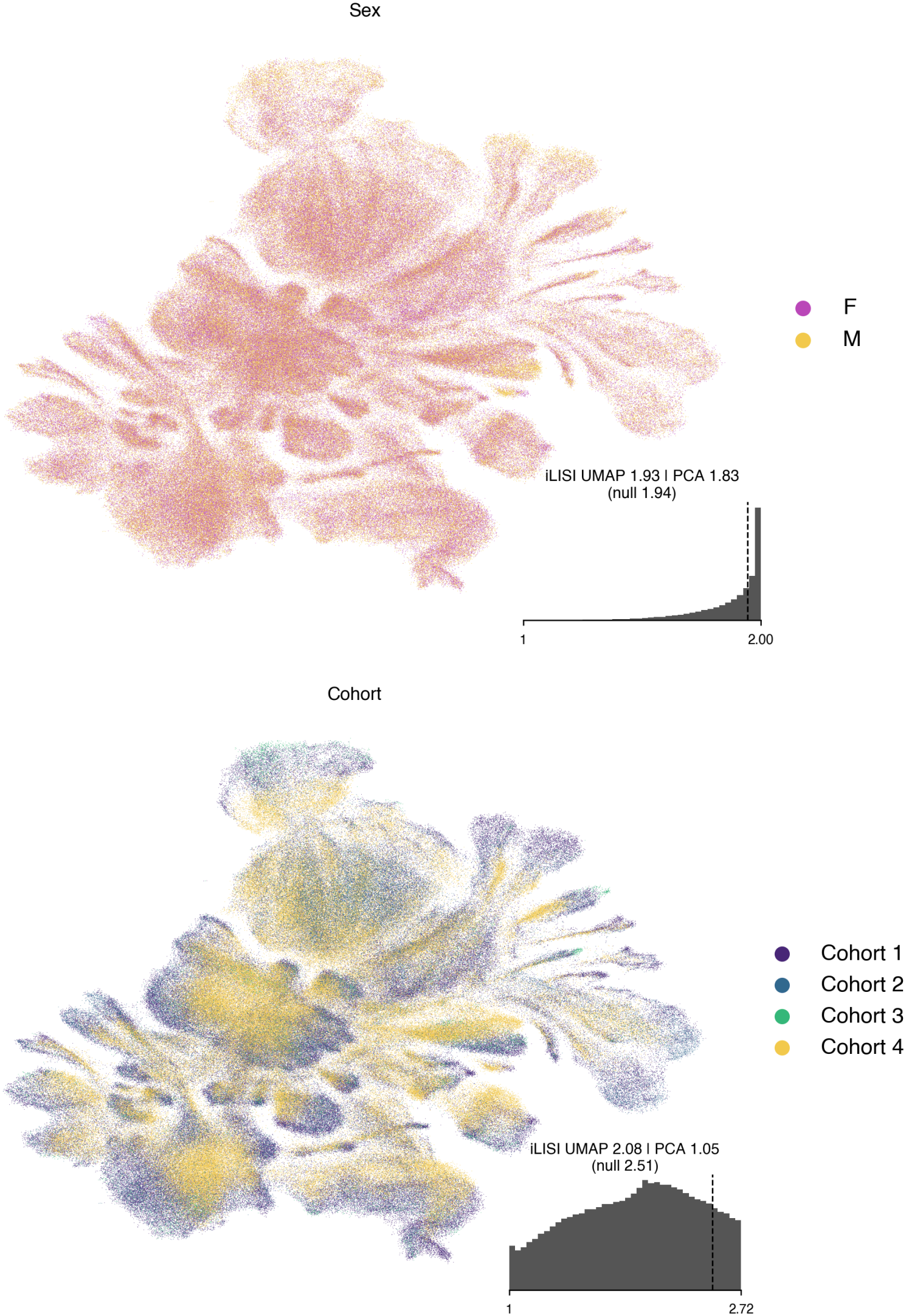
Samples are evenly distributed by sex and cohort on UMAP after integration.

**Supplementary Figure 7.**
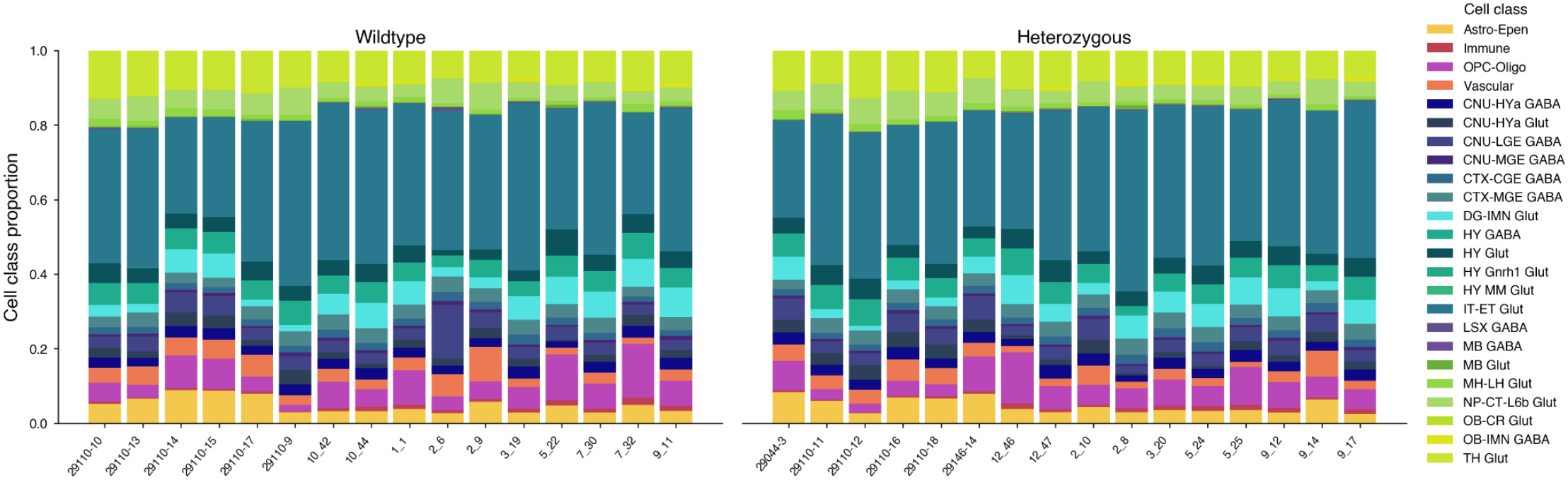
Cell class proportion per sample in snRNA-seq, split by wild-type (left) and heterozygous (right).

**Supplementary Figure 8.**
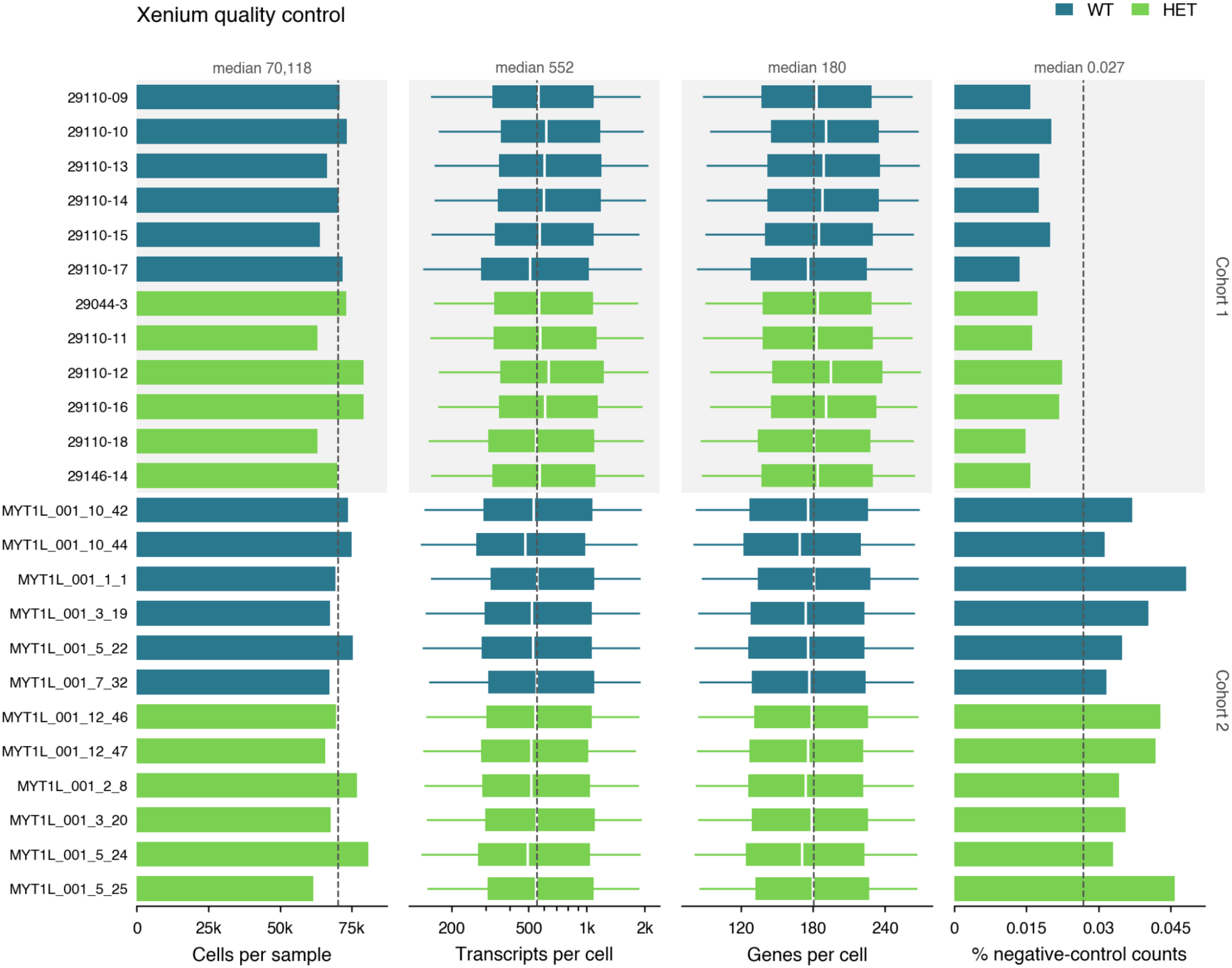
Quality control metrics for spatial including cells per sample, UMIs, genes per cell, and negative control counts.

**Supplementary Figure 9.**
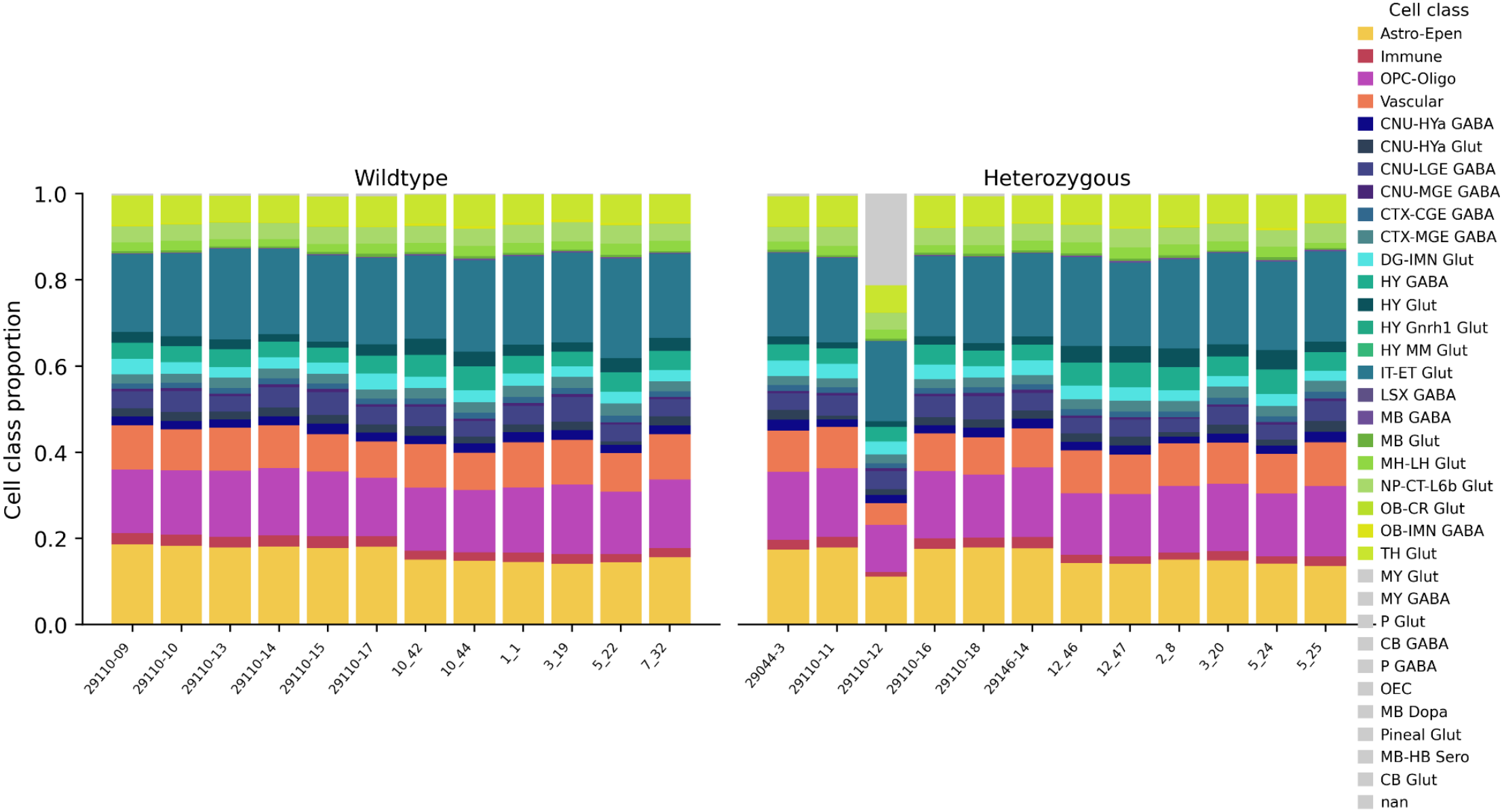
Cell class proportion per sample in spatial data, split by wild-type (left) and heterozygous (right).

**Supplementary Figure 10.**
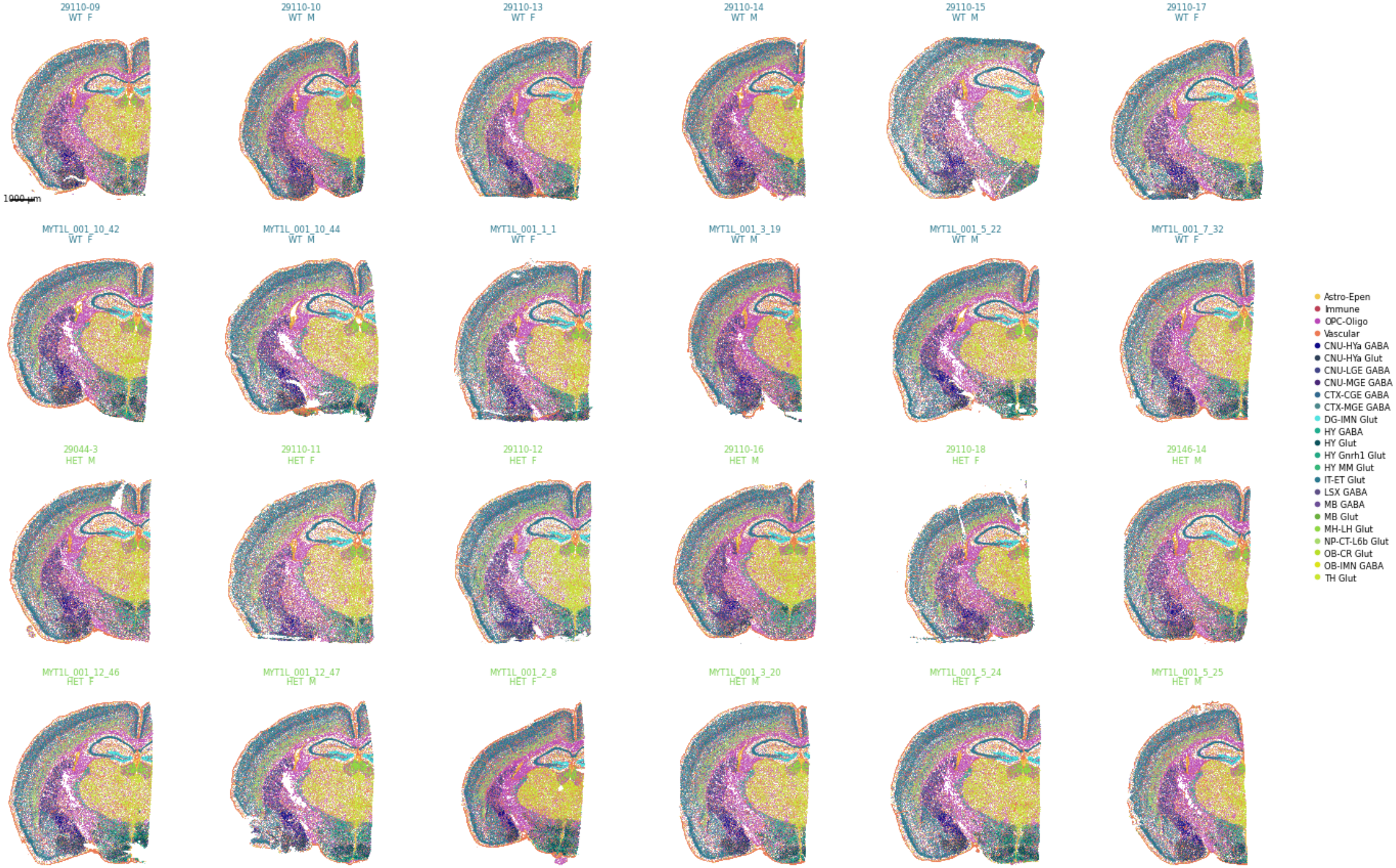
All spatial brain hemispheres with ABC atlas cell class labeled.

**Supplementary Figure 11.**
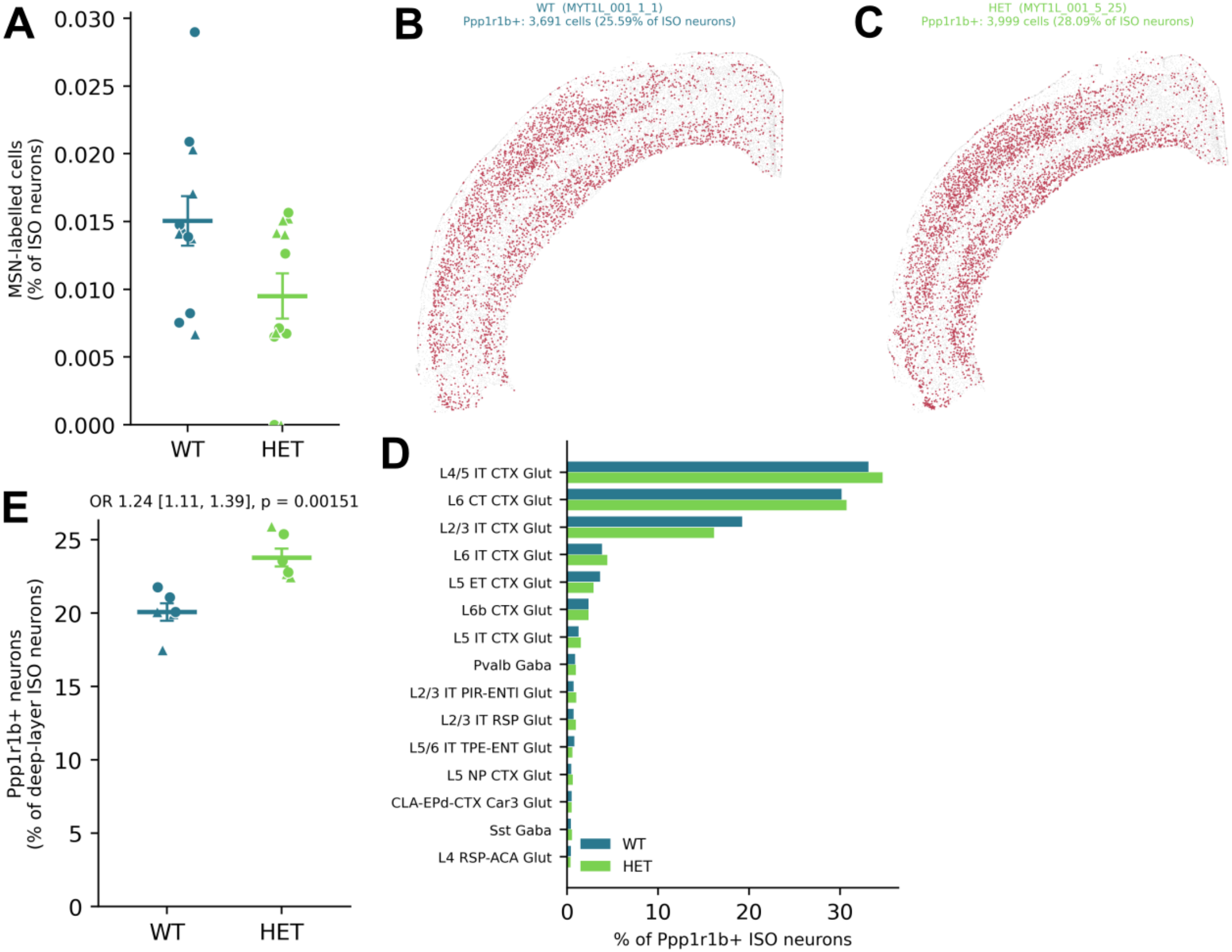
No differences in MSN and increase of Ppp1r1b+ cells in isocortex.

**Supplementary Figure 12.**
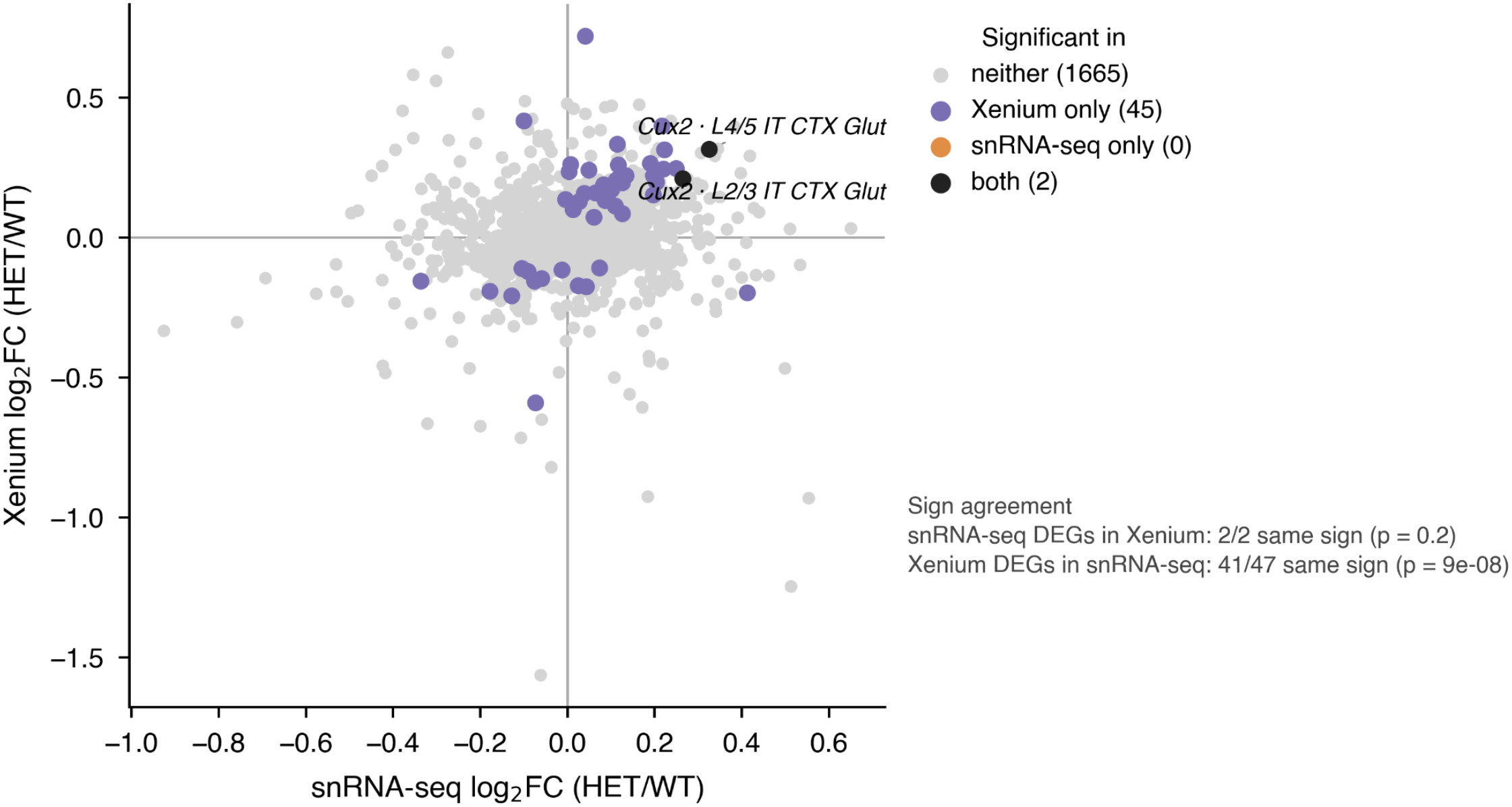
Transcription factor DEG-subclass pairs for genes shared between assays.

**Supplementary Figure 13.**
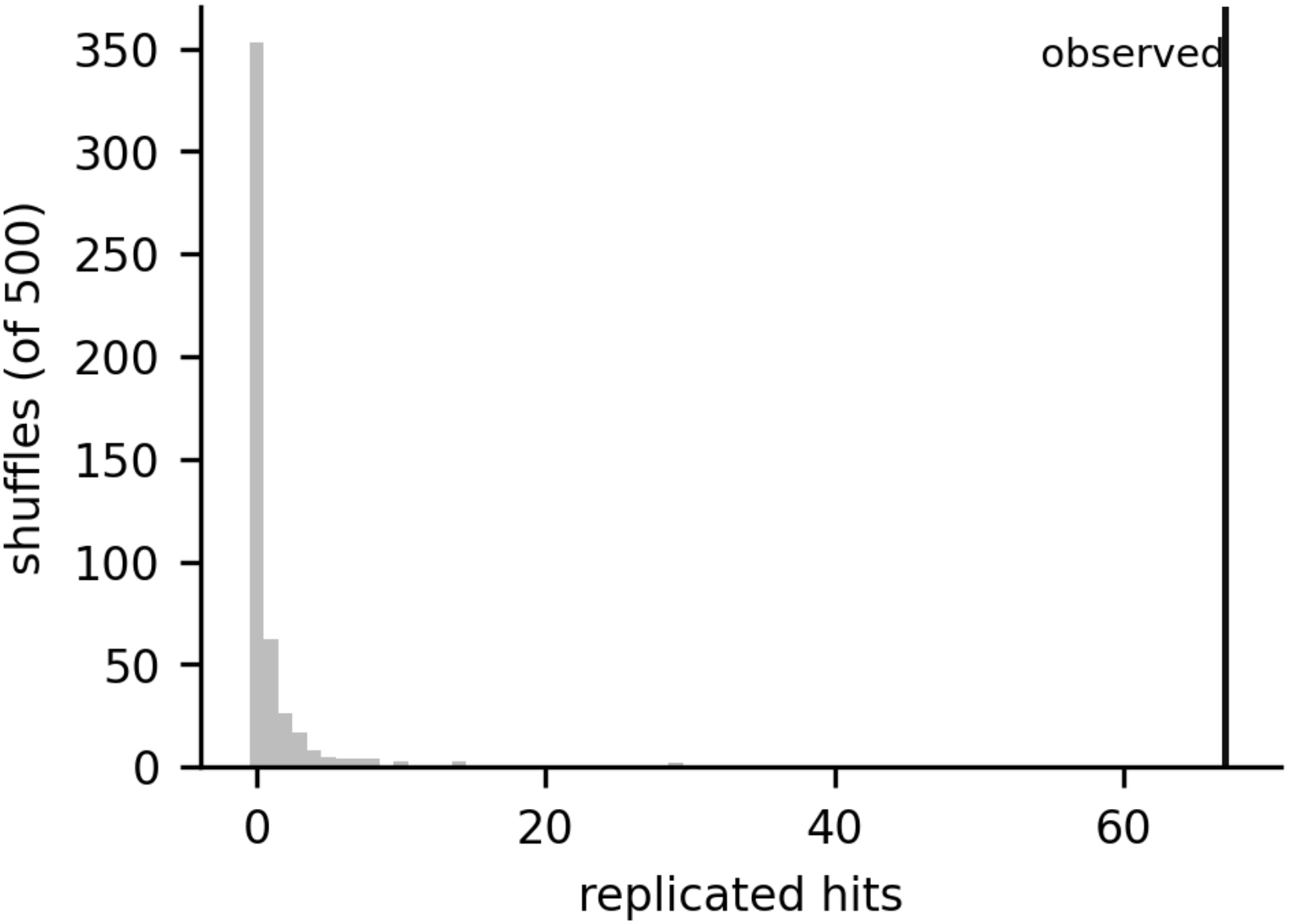
Post-hoc permutation/shuffled subclass-gene-behavior relationships replicated in both snRNA and Xenium.

**Supplementary Figure 14.**
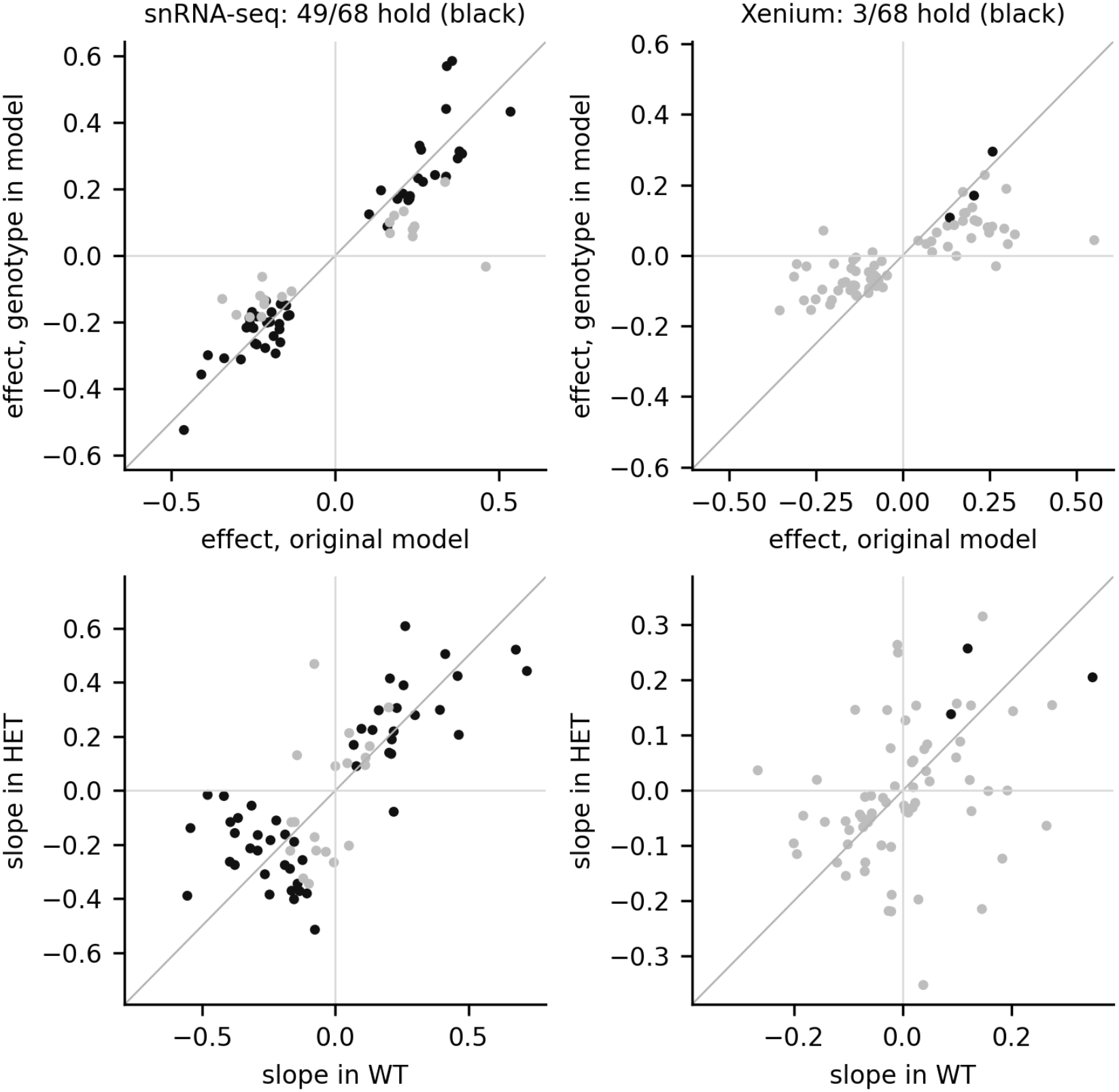
Post-hoc within-genotype subclass-gene-behavior relationships.

**Supplementary Table 1.** Animal cohort details and sizes.

|  | Behavior Data (Any) | No Behavior Data | Total |
|---|---|---|---|
| Single Cell + Xenium | 8 | 12 | 20 |
| Single Cell Data Only | 12 | 0 | 8 |
| Xenium Data Only | 4 | 0 | 4 |
| No Omics Data | 16 | 0 | 20 |
| Total | 40 | 12 | 52 |

